# Mucosa-associated *Adlercreutzia equolifaciens* attenuates colitis through hyperactive bile acid hydrolase

**DOI:** 10.64898/2026.12.01.769973

**Authors:** Jiayue Yang, Nozomu Obana, Shin Mukai, Sayaka Mizutani, Gaku Nakato, Isaiah Song, Akiyoshi Hirayama, Takamasa Ishikawa, Shuichi Shimma, Hiromi Saito, Sousuke Yoshida, Kazuhiro Sawada, Yuzuru Itoh, Yoshiaki Kise, Osamu Nureki, Nobuhiko Nomura, Shinji Fukuda

## Abstract

Intestinal mucosa-associated bacteria affect host physiology and are implicated in various human diseases, including inflammatory bowel disease (IBD), yet the detailed mechanisms remain poorly understood. In this study, using murine models, we found that the microbiome analysis of fecal surface swabs recapitulated those of colonic mucosa-associated communities. We identified *Adlercreutzia* as a previously unrecognized mucosa-associated genus in the colonic mucosa. Colonization of *Adlercreutzia equolifaciens* attenuated dextran sulfate sodium (DSS)-induced colitis in gnotobiotic mice. Metabolome analysis showed taurine accumulation in the cecal contents of *A. equolifaciens*-colonized mice, and taurine supplementation attenuated DSS-induced colitis in germ-free mice. *In vitro* assays indicated that the bile salt hydrolase of *A. equolifaciens* (AeBSH) has high deconjugation ability in releasing bile acid-conjugated taurine. This suggests that AeBSH-mediated taurine release promotes intestinal taurine accumulation and contributes to colitis attenuation. Structural and mutational analyses further revealed that peptide loops involved in substrate binding and tetramer formation of AeBSH contribute to its high activity. Metagenomic analysis of a human IBD cohort demonstrated that the relative abundance of *Adlercreutzia* and its BSH genes within the total BSH gene pool was lower in patients with ulcerative colitis, negatively correlating with disease severity. Collectively, these findings establish the protective role of the *A. equolifaciens*–BSH–taurine axis in gut homeostasis, underscoring *A. equolifaciens* as a novel live biotherapeutic product candidate for IBD.

## Introduction

The gut microbiota plays a pivotal role in maintaining host health. Gut microbes contribute to various host physiological functions including nutrient metabolism, immune modulation, and protection against pathogens ^1,2^. Alterations in the composition and function of the gut microbiota have been associated with inflammatory bowel disease (IBD) ^3^. In particular, gut microbiota derive various metabolites including short chain fatty acids, tryptophan-derived aryl hydrocarbon receptor ligands, and bile acid metabolites to affect intestinal immune responses and inflammation ^4–6^. Among gut microbes, intestinal mucosa-associated bacteria—those residing in close proximity to the epithelial mucosal surface—are believed to be particularly impactful due to their close proximity to the intestinal epithelium and potential interactions with the host immune system. These bacteria are known to shape immune responses through mechanisms such as T cell differentiation and immunoglobulin production, thereby influencing both local and systemic immunity ^7,8^. Disruption of the mucosal microbiota has been implicated in a variety of inflammatory disorders. In particular, alterations in the intestinal mucosa-associated microbiota have been reported in patients with IBD ^9^. In a seminal study, mucosal biofilms were demonstrated as being prominently associated with IBD lesions, underscoring the pathological significance of bacteria at the epithelial interface ^10^. Given their proximity to the host immune system and potential for pathogenesis, mucosa-associated bacteria represent a key target for understanding host-microbe interactions in health and disease. However, despite growing evidence linking mucosa-associated microbiota to intestinal inflammation, the mechanisms by which individual intestinal mucosa-associated bacteria influence intestinal inflammation remain incompletely understood. Investigating these bacteria remains technically challenging, as conventional approaches require invasive procedures that often necessitate animal sacrifice, are labor-intensive, and incur substantial costs ^11^. Fecal sampling is a non-invasive and widely used sampling method to study gut microbes. Previous studies have shown that the fecal surface is covered by a colon-derived mucus layer ^12,13^, suggesting that the surface mucus layer of feces contains colonic mucosa-associated microbes.

In this study, we developed a simple and non-invasive sampling method to obtain intestinal mucosal bacteria directly from fecal material. Using this method, we discovered that bacteria of the genus *Adlercreutzia*, which have been reported to be less abundant in IBD patients ^14–17^, inhabit the colon mucosal layer. Furthermore, the type strain has the ability to attenuate dextran sulfate sodium (DSS)-induced colitis in gnotobiotic mice through its hyperactive deconjugation activity.

## Results

### The fecal mucosal microbiome is similar in composition to the colonic mucosal microbiome

We initiated our study of colonic mucosa-associated microbes by first developing a non-invasive method for their collection. Many studies show that colonic mucus bound to the luminal content in the colon and bound to the fecal surface ^12,13,18^. We confirmed by fluorescence in situ hybridization (FISH) staining of murine samples that fecal surfaces are also covered by a mucus layer associated with bacterial cells (Fig. 1A). Thus, we hypothesized that it is possible to obtain colonic mucosa-associated microbes by swab sampling the surfaces of fecal material. To test this, we swabbed the surfaces of fecal samples from mice and conducted 16S rRNA gene amplicon sequencing for microbiome profile analysis. Since previous study used laser-capture microdissection to collect the colonic mucosa-associated microbes from the colonic inner mucus layer, which is the surfaces of colonic luminal content ^19^, we swabbed the surfaces of colonic luminal content from the colon of mice and analyzed the microbiome as well. Homogenized whole feces and whole colonic luminal content were included as controls. In unweighted UniFrac PCoA, the microbiomes of fecal surface samples were compositionally distinct from those of whole feces and whole colonic luminal content, and instead showed greater overlap with colonic luminal content surface samples (Fig. 1B). However, the separation was less distinct in weighted UniFrac PCoA. These data suggest that the fecal mucosa-associated microbiome shared similar taxa with that of the colonic luminal content surface. The greater group separation in unweighted UniFrac analysis suggests that differences in the presence or absence of low-abundance bacterial taxa may have contributed to the observed variation in microbial community composition. Although the microbiome profiles of fecal surfaces retained the compositional characteristics of whole feces (Fig. 1C), spearman analysis showed that the relative abundances of several genera differed from those of whole feces (Spearman’s rho, *P* < 0.05) (Fig. 1D). For instance, the bacteria belonging to the class Clostridia were strongly associated with the fecal surface group. These bacteria were previously reported as colonic mucosa-associated bacteria ^11,20^, which implies that the fecal surface microbiome reflect that of colonic mucosa. Among these, the *Adlercreutzia* genus in particular was strongly differentiated, showing higher relative abundance on fecal surfaces than in whole feces (Fig. 1E). FISH staining and microbiome analysis confirmed that *Adlercreutzia* were also localized to the colonic mucosa (Fig. 1F, G).

**Figure 1.**
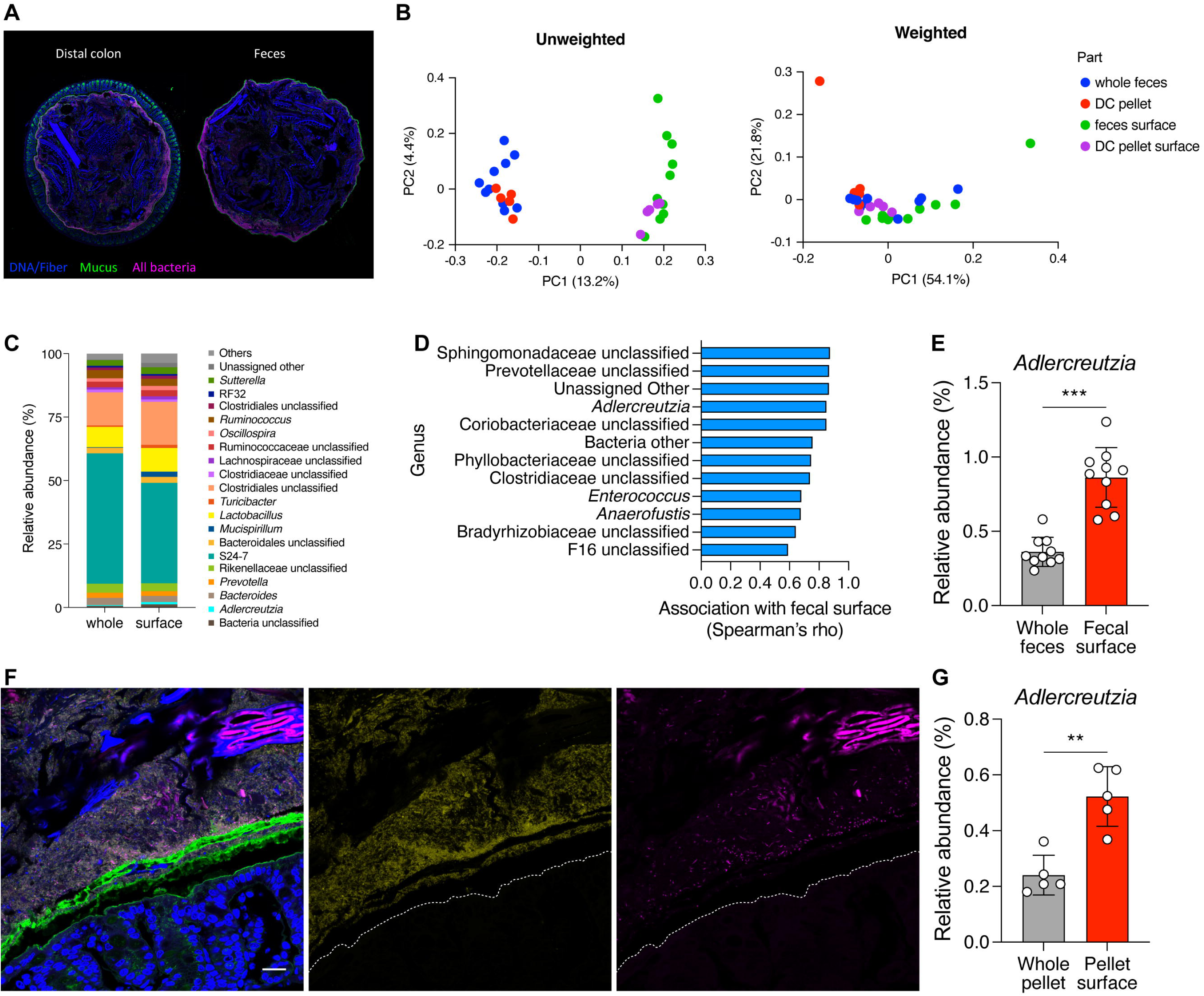
***Adlercreutzia* enrich in colonic mucus.** (A) FISH stain of the mice distal colon and feces. Left: distal colon, Right: feces. Blue: DNA stained by 4′,6-diamidino-2-phenylindole (DAPI) and the autofluorescence of diet fibers, green: mucus stained by Alexa488 conjugated Wheat germ agglutinin (WGA) lectin, magenta: all bacteria stained by Alexa555 conjugated Eub338 FISH probe. (B) UniFrac PCoA analysis of the microbiome of whole feces, distal colon (DC) pellet, fecal surface, and DC pellet surface. Mice number = 5, 2 feces were analyzed from each mouse. (C) Average microbiome composition of whole feces and fecal surface samples. Mice number = 5, 2 feces were analyzed from each mouse. (D) Genus associated with fecal surface (Spearman’s rho, *P* < 0.05). (E) Relative abundance of *Adlercreutzia* genus in mice whole feces and fecal surface. Mann-whitney test, *** *P* < 0.001 (F) FISH stain of *Adlercreutzia* in colon. Left: merge image, middle: all bacteria, right: *Adlercreutzia*/ autofluorescence of diet fibers. The dot lines in middle and right panel represent intestinal epithelia. Blue: DNA stained by DAPI and the autofluorescence of diet fibers, green: mucus stained by Alexa488 conjugated WGA lectin, yellow: all bacteria stained by Alexa555 conjugated Eub338 FISH probe, magenta: *Adlercreutzia* stained by Cy3 conjugated Adl1449 probe and the autofluorescence of diet fibers. The little dots were *Adlercreutzia*. Scale bar = 20 μm. (G) Relative abundance of *Adlercreutzia* genus in mice whole colonic pellet and pellet surface. Mann-whitney test, ** *P* < 0.01

### *Adlercreutzia* attenuate colitis in gnotobiotic mice

The composition of intestinal mucosa-associated microbiota has been reported to be altered in patients with IBD ^9^. In a previous cohort study, *Adlercreutzia* genus have been reported to be reduced in patients with IBD, and higher abundance has been associated with the responder to IBD treatment ^14^. Besides, a cross-cohort integrative analysis revealed that *Asaccharobacter celatus* (currently classified as *Adlercreutzia equolifaciens* subsp. *celatus*) was less abundant across six independent IBD cohorts ^15^. Ulcerative colitis (UC) is one of the major forms of IBD, and the DSS-induced colitis mouse model is a widely used experimental mouse model that recapitulates certain features of UC ^21^. Incidentally, we observed that *Adlercreutzia* were markedly decreased in mice with dextran sulfate sodium (DSS)-induced colitis (Fig. S1A, B). Together, these findings led us to hypothesize that *Adlercreuzia* may be associated to UC. To examine this potential relationship, we gavaged the type strain *A. equolifaciens* subsp. *celatus* JCM 14811^T^ to germ-free mice and found that *A. equolifaciens* failed to colonize the murine intestine by itself. Given that some bacteria require co-colonizers to successfully colonize the intestine ^22^, further evidenced by a recent study showing that *A. equolifaciens* required a co-colonizer in gnotobiotic mice ^23^, we searched for other bacteria that could presumably support *A. equolifaciens* colonization. We learned through correlation analysis of microbiome data in DSS-treated mice overtime that the relative abundance of the Lachnospiraceae *Ruminococcus* genus was positively correlated with *Adlercreutzia* (Fig S 1C). Thus, we co-administered a type strain of the Lachnospiraceae *Ruminococcus* genus, *Mediterraneibacter gnavus* JCM 6515^T^, a member of the family Lachnospiraceae formerly classified as *Ruminococcus gnavus*, with *A. equolifaciens* to germ-free mice. This co-administration successfully enabled stable colonization by *A. equolifaciens*. In light of this result, we then conducted a DSS-induced colitis experiment using two groups: mice mono-colonized with *M. gnavus*, and mice co-colonized with *A. equolifaciens* and *M. gnavus* (Fig. 2A). Co-colonized mice exhibited significantly improved survival rates compared to *M. gnavus* mono-colonized mice (P = 0.05), in addition to reduced weight loss and lower disease activity index (DAI) scores (Fig 2 B-D). These findings indicate that *A. equolifaciens* exerts protective effects against colonic inflammation.

**Figure 2.**
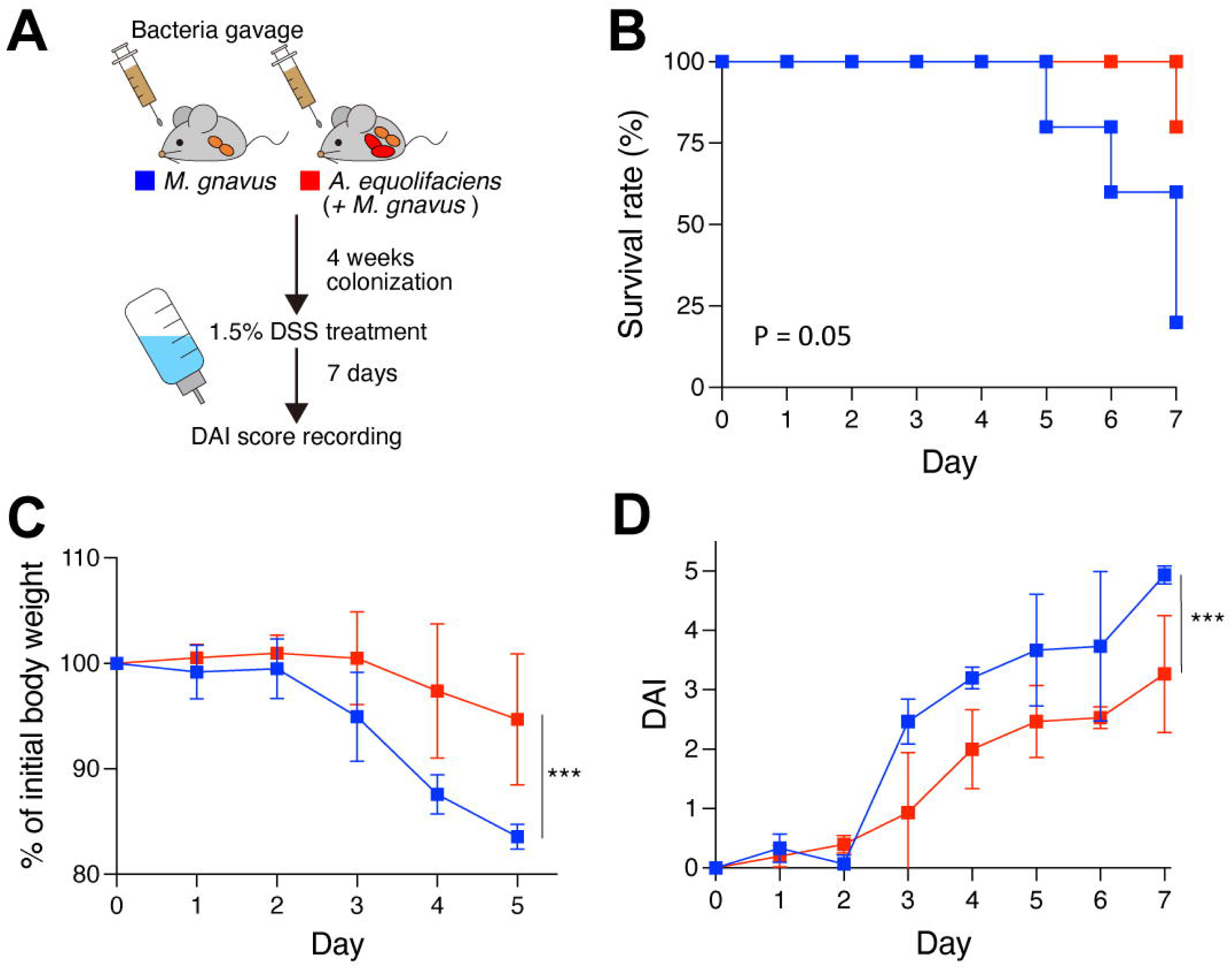
***Adlercreutzia equolifaciens* colonization attenuate DSS colitis in gnotobiotic mice.** (A) Schematic overview of the experimental design. Germ-free mice (n = 5 per group) were colonized with either *M. gnavus* alone or *A. equolifaciens* and *M. gnavus* for 4 weeks, followed by administration of 1.5% DSS in drinking water ad libitum to induce colitis. (B) Survival curves of gnotobiotic mice following DSS administration. (C) Body weight change of each group following DSS administration. Only mice surviving through day 5 were included in the analysis. (D) DAI scores during DSS administration. Blue indicates *M. gnavus* mono-colonized mice, and red indicates *A. equolifaciens* and *M. gnavus* co-colonized mice. Data in C and D represent mean ± SD. Statistical analysis: (B) generalized Wilcoxon test (P = 0.05) and (C, D) two-way ANOVA (\*\*\**P* < 0.001). n = 5 mice per group.

### Anti-inflammatory metabolites enriched in cecum content of *A. equolifaciens* gnotobiotic mice

To investigate the mechanism underlying the anti-inflammation effect of *A. equolifaciens*, we performed metabolome profiling of cecal contents from germ-free mice against those mono-colonized with *M. gnavus* and co-colonized with *A. equolifaciens* and *M. gnavus*. Capillary electrophoresis time-of-flight mass spectrometry (CE-TOFMS) analysis followed by principal component analysis (PCA) revealed that each group formed distinct clusters, indicating unique metabolic profiles (Fig. 3A). Loading plots from PCA suggested that taurine and ornithine were major contributors to the variance associated with the *A. equolifaciens*-colonized group (Fig. 3B). Enrichment analysis suggested that taurine and hypotaurine metabolism, bile acid biosynthesis, and spermidine and spermine biosynthesis, all of which are taurine and ornithine-related pathways, were enriched in the *A. equolifaciens*-colonized group (Fig. 3C). Elevated levels of taurine were also confirmed in this group (Fig. 3D). It is worth noting that taurine is mainly sourced from microbe-driven deconjugation of bile acids in the gut ^24^. We also confirmed a modest decrease in taurocholate (P = 0.15) and accumulation of cholate in the *A. equolifaciens* co-colonized group compared to the *M. gnavus* mono-colonized group (Fig. 3E, F). An elevated level of ornithine was also confirmed in the *A. equolifaciens*-colonized group (Fig. 3G). Since ornithine is a catabolite of arginine and *A. equolifaciens* is known to require arginine for growth, the accumulation of ornithine appears to reflect *A. equolifaciens*–driven arginine metabolism. As evidence, arginine level were reduced in *A. equolifaciens*-colonized mice (Fig. 3H). Together, these results indicated that *A. equolifaciens* colonization alters the murine intestinal metabolic profile, particularly affecting bile acid and arginine metabolism, leading to the accumulation of taurine and ornithine.

**Figure 3.**
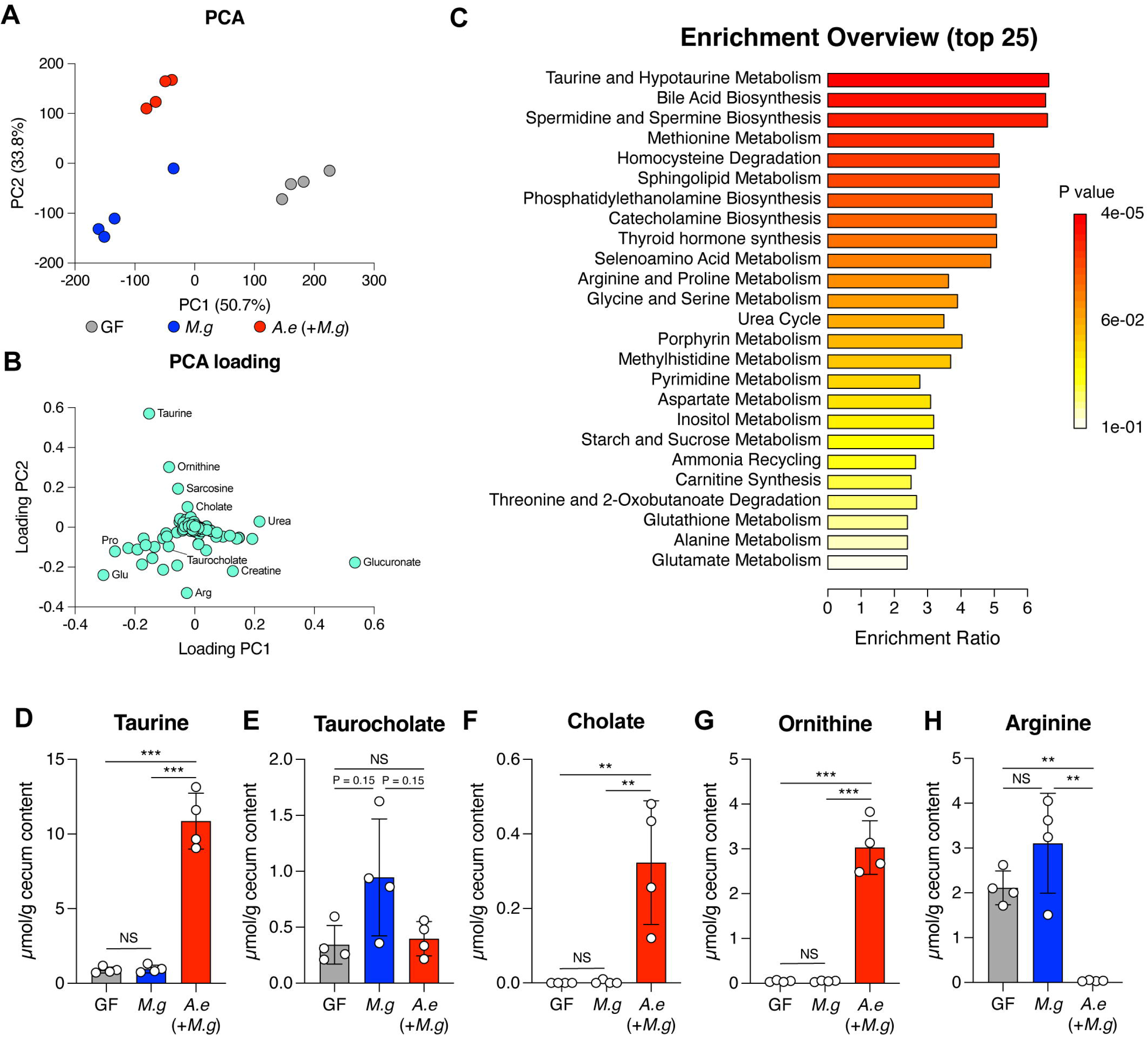
***A. equolifaciens* colonized mice have distinct intestinal metabolome profiles Tukey-Kramer test, ** *P* < 0.01, *** *P* < 0.001, NS: not significan**t (A and B) Principal component analysis (PCA) score plot (A) and loading plot (B) of cecal metabolomic profiles obtained by CE-TOFMS. Pareto variance scaling was applied before PCA. (C) Metabolite set enrichment analysis (MSEA) of cecal metabolomic profiles using MetaboAnalyst and SMPDB. (D–H) Concentrations of taurine (D), taurocholate (E), cholate (F), ornithine (G), and arginine (H) in cecal contents. GF, germ-free mice; M.g, *M. gnavus* mono-colonized mice; A.e (+M.g), *A. equolifaciens* and *M. gnavus* co-colonized mice. Data in (D)–(H) represent mean ± SD. Statistical analysis: Tukey–Kramer test with false discovery rate (FDR) correction; \*\**P* < 0.01, \*\*\**P* < 0.001; NS, not significant. n = 4 mice per group.

### Taurine which accumulated in *A. equolifaciens* colonized murine intestine attenuate colitis

Taurine and ornithine are known to be implicated in anti-inflammatory pathways^25,26^. Thus, we hypothesized that these metabolites were mediating the observed anti-inflammatory effect against DSS-induced colitis. To assess this, we administered taurine and ornithine to germ-free mice in an additional DSS-induced colitis experiment (Fig 4A). Taurine supplementation significantly reduced weight loss and DAI scores compared to the control group (*P* < 0.001), whereas ornithine did not exhibit clear protective effects (Fig. 4B, C). Since taurine accumulated in the intestine of *A. equolifaciens*-colonized mice, the results suggest that *A. equolifaciens* may attenuate DSS-induced colitis through the release of taurine.

**Figure 4.**
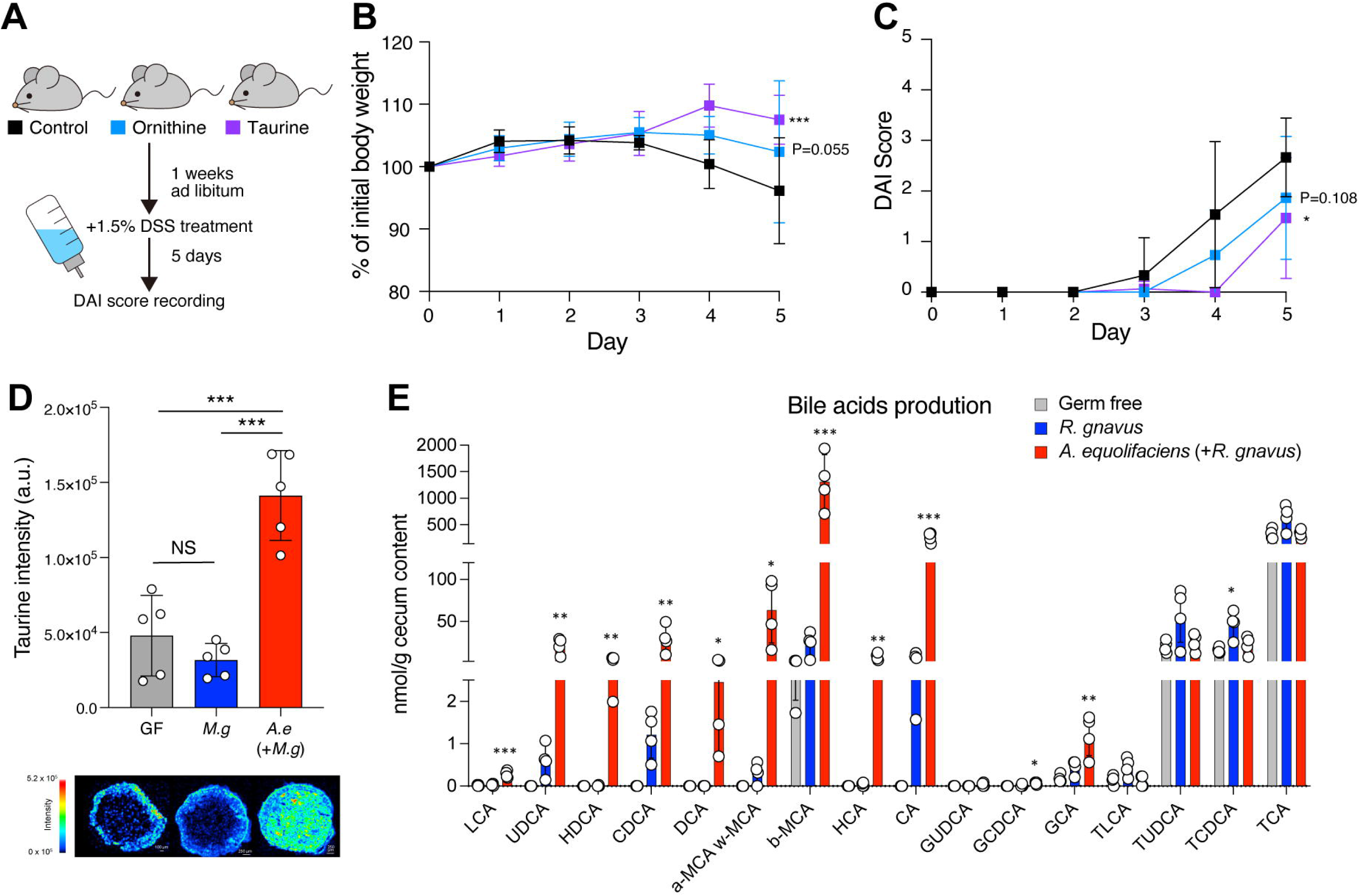
**Taurine attenuates DSS colitis and accumulates in colonic lumen of *A. equolifaciens* colonized mice.** (A) Schematic representation of the experimental design. Germ-free mice (n = 5 per group) received either taurine or ornithine (15 mM) in drinking water *ad libitum* for 1 week, followed by administration of 1.5% DSS in drinking water containing the respective supplements. (B and C) Changes in body weight (B) and DAI scores (C) during DSS administration. Black indicates germ-free control mice, purple indicates taurine-supplemented mice, and blue indicates ornithine-supplemented mice. Data in (B) and (C) are presented as mean ± SD. (D) Imaging MS analysis of taurine distribution in the colonic lumen. Upper panel: Quantification of taurine signal intensity in each group. Data represent mean ± SD. Lower panel: Representative MS images showing the spatial distribution of taurine in the colon. (E) Bile acid profiles of cecal contents in each experimental group. Statistical analysis: two-way ANOVA with FDR correction, compared with the control group (B and C); Tukey–Kramer test with FDR correction (D); and Dunnett’s test with FDR correction, compared with the germ-free group (E). \**P* < 0.05, \*\**P* < 0.01, \*\*\**P* < 0.001; NS, not significant. Unmarked comparisons in (E) were not statistically significant.

Since the inflammation of colitis take place in colon, we performed mass spectrometry imaging to visualize the concentration of taurine in the colonic lumen. Colonic cross-section samples of non-treated germ free mice, *M. gnavus* mono-colonized mice, and *A. equolifaciens* + *M. gnavus* co-colonized mice were analyzed. Mice in the *A. equolifaciens* group showed higher luminal taurine levels compared to germ-free and *M. gnavus* mono-colonized mice (Fig. 4D), indicating that taurine was enriched in the colonic luminal contents of *A. equolifaciens* co-colonized mice. This observation was consistent with CE-TOFMS metabolome data quantifying taurine levels in the cecal contents (Fig. 3D), indicating that colonic taurine was enriched in the presence of *A. equolifaciens*.

In order to further investigate the mechanism of inflammation attenuation in the host, we next performed RNA-seq analysis on colonic tissue from DSS-treated mice, comparing *M. gnavus* mono-colonized mice with *A. equolifaciens* + *M. gnavus* co-colonized mice, and germ-free control mice group with taurine-fed mice (Fig S2A, B). Thirteen genes, including *Mfap4*, *Serpinh1*, *Grem1*, and *Fmod* were commonly upregulated in both *A. equolifaciens*-colonized and taurine-supplemented mice, whereas five genes were commonly downregulated. Gene ontology (GO) enrichment analysis of the commonly upregulated genes showed associations with biological processes related to extracellular matrix organization, including collagen fibril organization and extracellular structure organization (Fig S2C), suggesting that taurine and *A. equolifaciens* share similar mechanisms in promoting mucosal healing.

*A. equolifaciens* has deconjugation activity and release taurine.

Microbe-driven deconjugation of taurine-conjugated bile acids is a major pathway contributing to taurine accumulation in the intestine ^27^, with a recent study showing that *A. equolifaciens* is capable of bile acid deconjugation as well ^23^. Analyzing the bile acid profiles of the *A. equolifaciens*-colonized mice using liquid chromatography–triple quadrupole mass spectrometry (LC-QqQMS) revealed that unconjugated bile acids were enriched in *A. equolifaciens*-colonized mice (Fig. 4E), which is consistent with our expectations that *A. equolifaciens* indeed releases taurine through deconjugation of taurine-conjugated bile acids.

### Heterologous expression of *A. equolifaciens*-derived bile salt hydrolase attenuate DSS-induced body weight loss

Gut microbes express bile salt hydrolases (BSHs) to deconjugate bile acids and release taurine or glycine, which is the initial step in secondary bile acid production ^28^. The elevated taurine levels observed in the *A. equolifaciens*-colonized group suggest potent deconjugation ability by *A. equolifaciens* BSH (AeBSH) against taurine-conjugated bile acids. As genetic tools for generating knockout mutants in *A. equolifaciens* have not been established, we employed an *Escherichia coli*-based heterologous expression system to investigate the contribution of AeBSH to colitis attenuation. We constructed an AeBSH genomic insertion strain of *E. coli* BW25113 Δ*gatC*. We chose theΔ*gatC* strain but not wild type strain because mutations in *gatC* arise rapidly in *E. coli* BW25113 within two weeks after the colonization in germ-free mice in our previous study ^29^. We amplified the putative BSH-encoding gene ADLECEL_RS06985 from the *A. equolifaciens* JCM14811^T^ genome ^30^ and inserted it into the *intS* gene of *E. coli*Δ *gatC* (Fig S. 3A). Our previous study confirmed that genomic insertion in this gene has no effect on the growth of *E. coli* BW25113 ^29^. We then colonized AeBSH *E. coli* in germ-free mice and induced DSS colitis (Fig S. 3B). A strain carrying a genomic insertion of fluorescence protein mVenus was used as a control. The results showed that AeBSH *E.coli* modestly attenuated body weight loss compared to the control group, although the effect was weaker than in the original *A. equolifaciens*-colonized mice (Fig S. 3C). In contrast, DAI score showed no significant differences between AeBSH *E. coli* and the control group (Fig S. 3D). However, we did observe a trend toward higher taurine accumulation in the intestine of the AeBSH *E. coli* group than in the control *E. coli* group (P = 0.053) (Fig S. 3E). These observations prompted us to continue characterizing the enzymatic activity and structural features of AeBSH.

### AeBSH has high deconjugation activity

To further investigate the deconjugation activity and taurine release by *A. equolifaciens*, we cloned the AeBSH gene into an IPTG-inducible plasmid, expressed the His-tagged protein in *Escherichia coli*, and purified by His-tag purification (Fig S. 4A). We compared the deconjugation activity of purified AeBSH to the BSH from *Bifidobacterium longum* SBT2928 (BlBSH), a strain known for its high BSH activity among gut microbes ^24,31^. Enzymatic assays revealed that AeBSH exhibited approximately 64-fold higher catalytic activity (Kcat: 37937.8±5992.8) toward taurocholic acid than BlBSH (Kcat: 589.5±53.5), indicating a highly potent deconjugation and taurine release capacity (Fig. 5A, B, Table 1). Interestingly, AeBSH remained active in high concentrations of TCA up to 250 mM, while BlBSH lost its activity at concentrations higher than 6 mM (Fig 5C, D), suggesting that AeBSH is more tolerant of high TCA concentration. We further compared the thermal stability of both BSHs. Nano differential scanning fluorimetry (nanoDSF) showed greater thermal stability in AeBSH compared to BlBSH. While BlBSH showed an inflection temperature of around 55–60°C, AeBSH had a higher inflection temperature of around 65°C (Fig. 5E). When examining the BSH activity of both enzymes, as expected, AeBSH maintained its enzyme activity up to between 60°C and 70°C, while BlBSH showed gradually reduced activity at comparatively lower temperatures of between 40°C and 60°C (Fig. 5F, G). Furthermore, after one day of storage at 4°C, AeBSH retained activity comparable to Day 0, whereas BlBSH lost over half of its activity (Fig. 5H). AeBSH was even able to retain its activity after one month of storage (Fig. 5H). Collectively, we concluded that AeBSH has greater deconjugation activity and stability compared to BlBSH.

**Figure 5.**
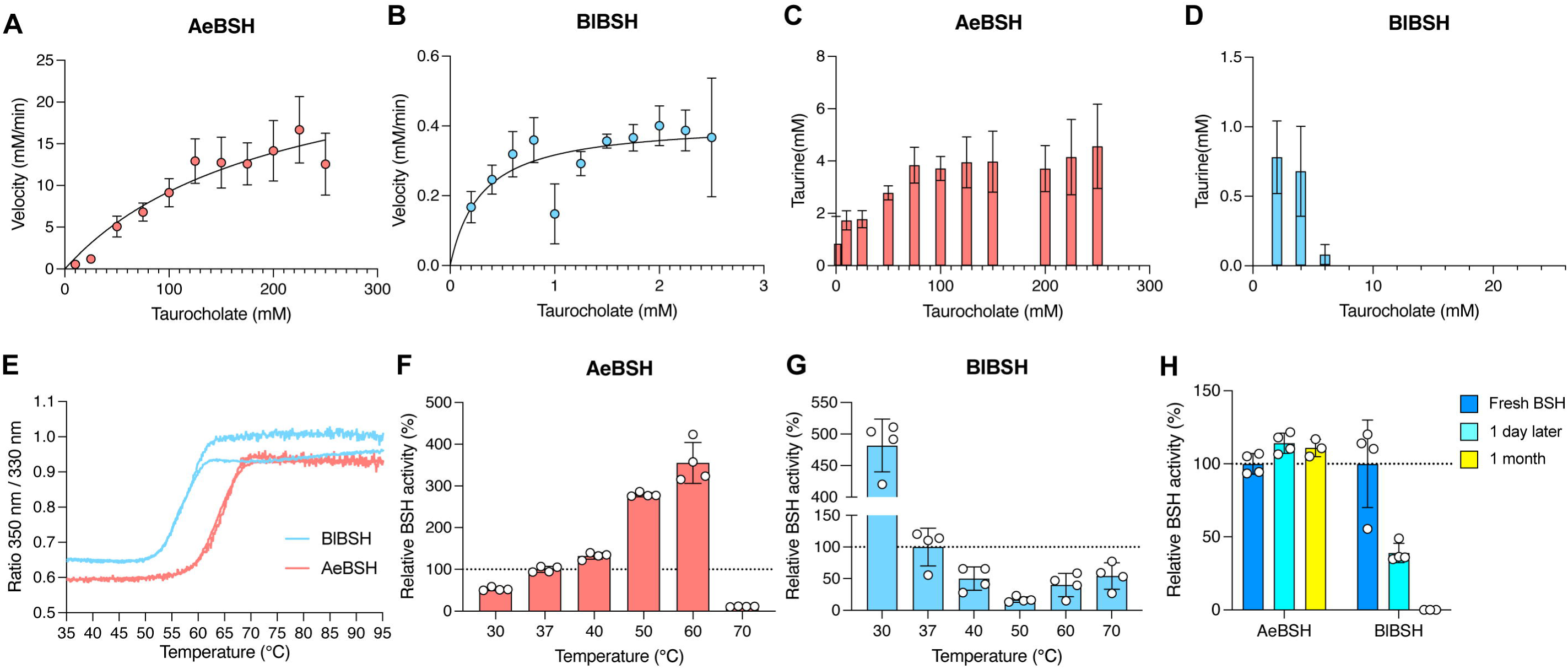
**BSH of *A. equolifaciens* exhibits high ability to release taurine from TCA and high thermal stability.** (A and B) Michaelis–Menten kinetics of AeBSH (A) and BlBSH (B) using taurocholic acid (TCA) as the substrate (n = 3 independent experiments). (C and D) TCA deconjugation activity of AeBSH (C) and BlBSH (D). AeBSH was measured at TCA concentrations ranging from 0 to 250 mM (0, 10, 25, 50, 75, 100, 125, 150, 200, 225, and 250 mM). BlBSH was measured at TCA concentrations ranging from 0 to 25 mM (0, 2, 4, 6, 8, 10, 12.5, 15, 17.5, 20, 22.5, and 25 mM). Taurine released after incubation for 1 min at 37°C was quantified using the ninhydrin assay (n = 3 independent experiments). (E) Stability of AeBSH and BlBSH over time (n = 3 or 4 independent experiments). (F) Thermal unfolding profiles of AeBSH and BlBSH measured using Tycho. Representative profiles from two independent experiments are shown. (G and H) Thermal stability of AeBSH (G) and BlBSH (H) (n = 4 independent experiments). Data in (A)–(E), (G), and (H) are presented as mean ± SD.

**Table 1.** Michaelis–Menten kinetic parameters of AeBSH, BlBSH, and AeBSH chimeras.

|  | AeBSH WT | BlBSH WT | AeBSH Chimera loop 126–140 | AeBSH Chimera C23S–E24F | AeBSH Chimera W179F | AeBSH Chimera loop 189–215 |
|---|---|---|---|---|---|---|
| Kcat (min) | 37937.8±5992.8 | 589.5±53.5 | 29444.4±574.9 | 2775.6±194.0 | 42528.9±937.5 | 309.1±60.0 |
| Km (mM) | 201.8±22.1 | 0.4±0.1 | 83.1±4.0 | 26.3±2.3 | 182.3±13.1 | 0.3±0.2 |

Values are mean ± standard error of the mean.

### Substrate binding and tetramerization determine AeBSH activity and stability

To investigate the structural basis for AeBSH’s high activity and stability, we performed cryo-electron microscopy analysis of AeBSH (Fig S5A-D, Table S1) and determined its structure at near-atomic resolution (2.48 Å) (Fig. 6A). The cryo-EM structure shows that AeBSH forms a tetramer, similar to other BSHs (Fig. 6B). BSHs belong to the N-terminal nucleophilic (Ntn) hydrolase superfamily and undergo autocatalytic cleavage to generate an N-terminal catalytic cysteine residue ^32,33^. Similar to other BSHs, AeBSH forms a tetramer and undergoes autocatalytic removal of the initiator methionine, exposing the catalytic Cys2 residue ^34,35^. AeBSH and BlBSH share 54.26% amino acid sequence identity (Fig. S5E). Although both AeBSH and BlBSH possess highly similar 3D structures, structural analysis suggests that there are several differences in amino acid residues at the substrate binding site and tetramerization interface (Fig. 6C, Fig. S5E). Focusing on these differences critical for enzymatic activity, we generated four chimeric proteins in which these regions in AeBSH were replaced with their corresponding residues in BlBSH. Specifically, two chimeras targeted the substrate binding site (loop 126-140; C23S-E24F), whereas the other two targeted the tetramerization interface (W179F; loop 189-215) (Fig. 6C, Fig S5E). Enzymatic assays revealed that chimera loop 126-140 and W179F retained similar activity to wild-type AeBSH (AeBSH WT), while chimera C23S-E24F and chimera loop 189-215 exhibited reduced kcat values (Fig 5A, Fig. 6D, Table 1). Chimera C23S-E24F showed significantly lower kcat values comparable to AeBSH WT, whereas chimera loop 189-215 exhibited even lower activity. Notably, similar to BlBSH, chimera loop 189-215 lost its activity in concentrations higher than 4 mM (Fig. S5F). These results suggest that the residues substituted in chimera C23S-E24F primarily contribute to catalytic activity, whereas those in chimera loop 189-215 are likely involved in enzyme stability. Interestingly, chimera loop 126-140 showed reduced Km values compared to AeBSH WT, suggesting that this substitution enhanced substrate affinity (Fig. 6D, Table 1).

**Figure 6.**
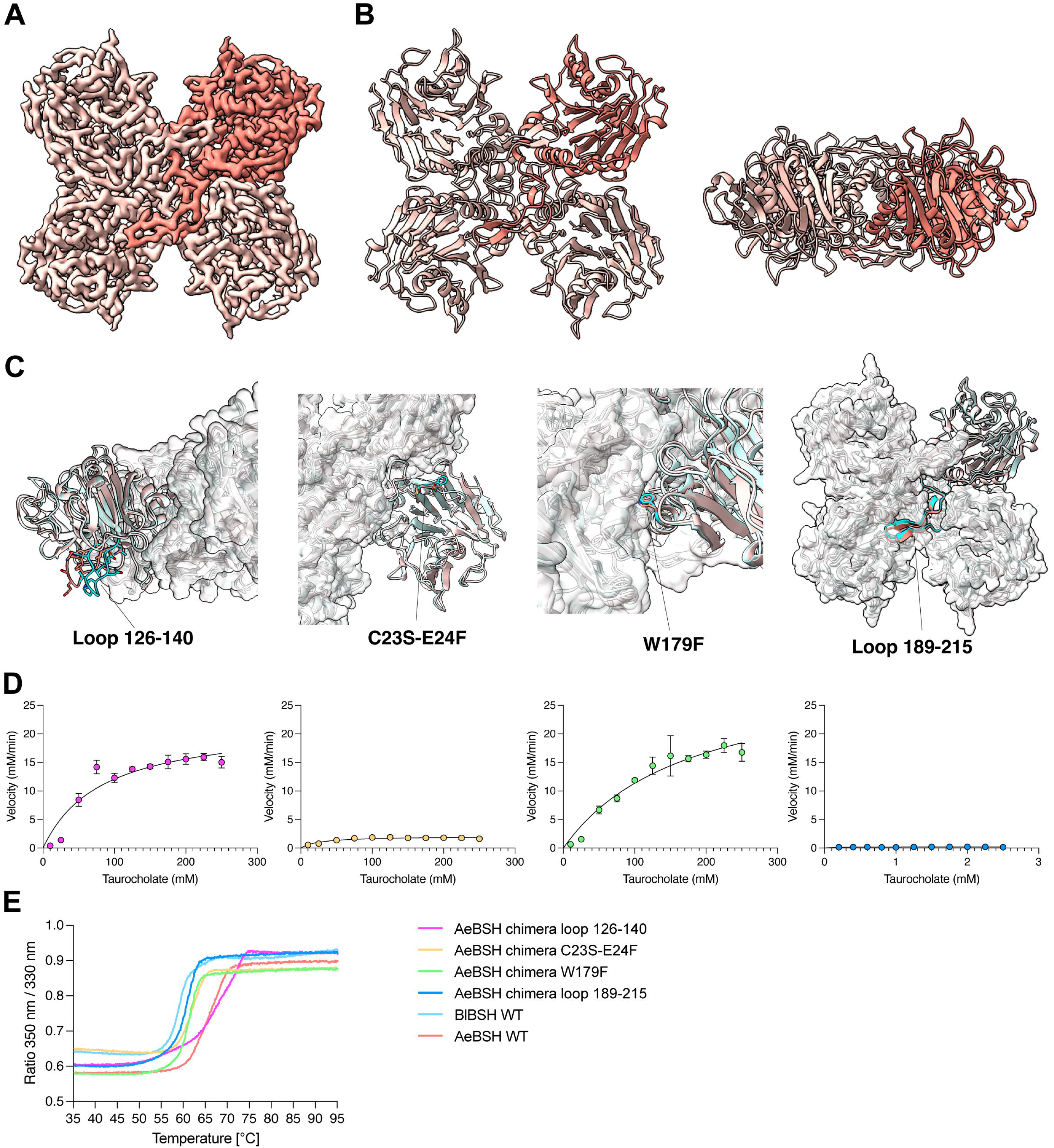
**Structural and mutational analyses of AeBSH identify specific residues important for its high catalytic activity.** (A) Cryo-EM density map of AeBSH at 2.48 Å resolution. The AeBSH tetramer is shown with one protomer colored dark pink and the remaining three protomers colored light pink. (B) Ribbon representation of the cryo-EM structure of the AeBSH tetramer shown in front and side views. One protomer is shown in dark pink, while the remaining three protomers are shown in light pink. (C) Structural superposition of AeBSH and BlBSH. The tetramers are shown as cryo-EM density maps, with one protomer from each tetramer displayed as a ribbon representation for structural comparison. AeBSH is shown in pink and BlBSH in light blue. (D) Michaelis–Menten curves for AeBSH chimeric proteins. From left to right: chimera loop 126–140, chimera C23S–E24F, chimera W179F, and chimera loop 189–215. Data are presented as mean ± SD. (E) Tycho thermal unfolding profiles of wild-type AeBSH, wild-type BlBSH, and AeBSH chimeras.

In Tycho thermal shift analysis, chimeras C23S-E24F, W179F, and loop 189-215 exhibited reduced thermal stability compared to AeBSH WT (Fig. 6H). However, of these, chimera W179F retained deconjugation activity comparable to that of AeBSH WT (Fig. 6F, Table 1). Altogether, these findings suggest that the high deconjugation activity of AeBSH is not directly attributable to its thermal stability.

### The abundance of *Adlercreutzia* BSH was lower in patients with ulcerative colitis

DSS-induced colitis shares many similarities with human UC^21^. This raised the question of whether *Adlercreutzia*-associated BSH genes are less abundant in the gut microbiomes of patients with UC. To answer this question, we analyzed a publicly available Spanish shotgun metagenomic cohort^16^ using a curated BSH reference set. The overall abundance of BSH genes was significantly lower in patients with ulcerative colitis (UC) relative to healthy controls, and was progressively lower from E1 to E3 disease extent (E1, proctitis; E2, left-sided colitis; E3, extensive colitis) (Fig. 7A, B). Furthermore, the abundance of BSH genes assigned to the genus *Adlercreutzia* was significantly lower in patients with UC than in healthy controls and further decreased from E1 to E3 disease extent (Fig. 7C, D). Furthermore, the relative abundance of *Adlercreutzia* BSH within the total BSH pool was significantly lower in patients with UC and decreased in E2 and E3 disease extent (Fig. 7E, F). Altogether, these data suggest that *Adlercreutzia* BSH is negatively correlated with disease extent in UC.

**Figure 7.**
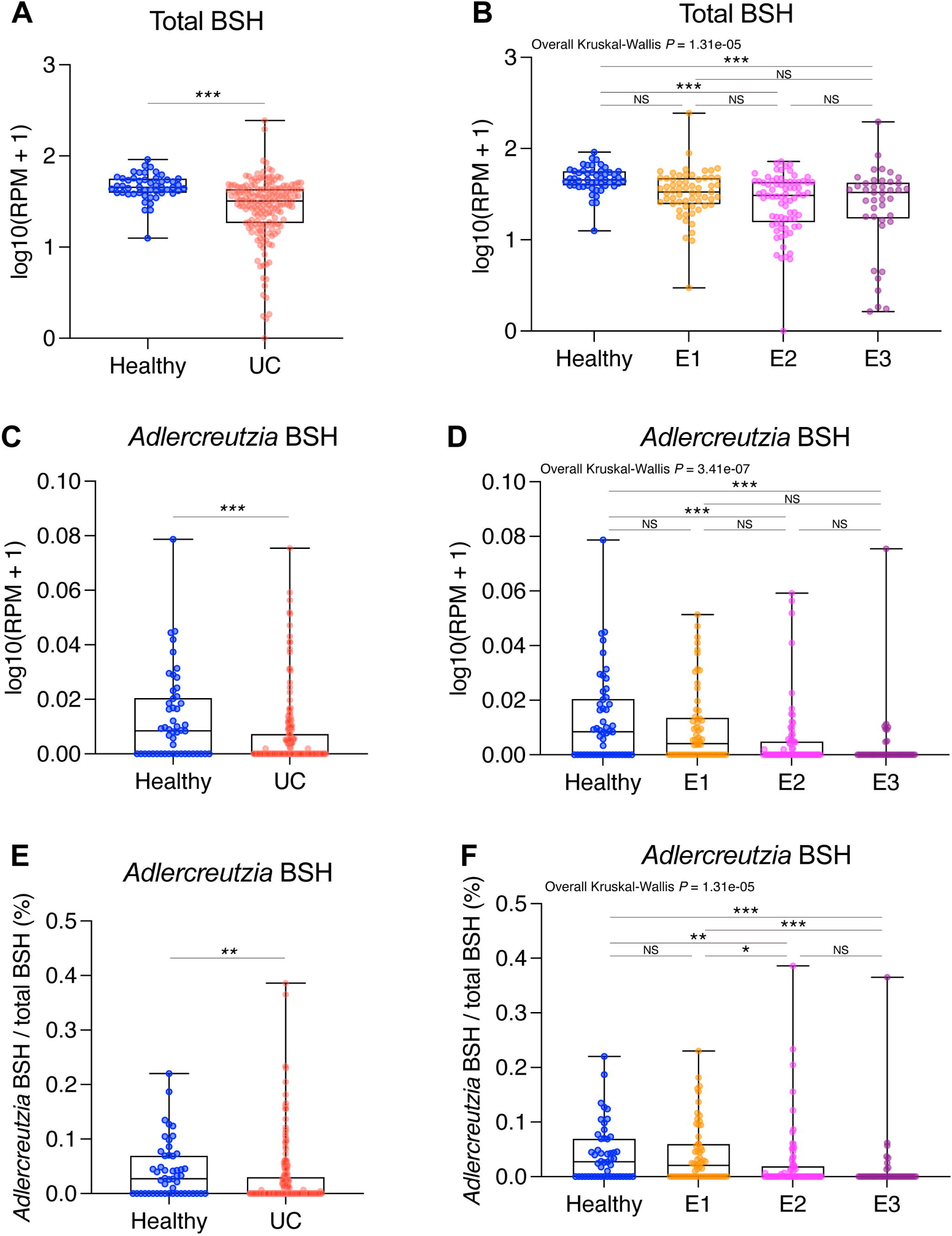
**The abundance of *Adlercreutzia* BSH decreased in UC patients** (A) Total BSH abundance in healthy individuals and patients with ulcerative colitis (UC). (B) Total BSH abundance in healthy individuals and patients with UC stratified by disease extent (E1, proctitis; E2, left-sided colitis; E3, extensive colitis). (C) *Adlercreutzia* BSH abundance in healthy individuals and patients with UC. (D) *Adlercreutzia* BSH abundance in healthy individuals and patients with UC stratified by disease extent (E1, proctitis; E2, left-sided colitis; E3, extensive colitis). (E) Relative abundance of *Adlercreutzia* BSH within the total BSH abundance in healthy individuals and patients with UC. (F) Relative abundance of *Adlercreutzia* BSH within the total BSH abundance in healthy individuals and patients with UC stratified by disease extent (E1, proctitis; E2, left-sided colitis; E3, extensive colitis). Data are presented as mean ± SD. Statistical analysis: Mann–Whitney U test (A, C, and E) and Kruskal–Wallis test followed by pairwise Mann–Whitney U tests with Holm correction for multiple comparisons (B, D, and F). \*\**P* < 0.01, \*\*\**P* < 0.001.

## Discussion

Various cohort studies have reported a lower abundance of *Adlercreutzia* and related taxa, including *Asaccharobacter celatus* (currently classified as *Adlercreutzia equolifaciens* subsp. *celatus*), in patients with IBD ^14–17^. However, whether *Adlercreutzia* directly influences intestinal inflammation in IBD and the mechanisms underlying its effects on host health remained unclear. Here, we experimentally demonstrate the protective effect of *A. equolifaciens* against colitis and provide mechanistic insights into its role in modulating intestinal inflammation.

Although the class Coriobacteriia within the phylum Actinomycetota is a less-represented populations in gut microbiota, it includes several gut-resident genera such as *Eggerthella*, *Collinsella*, and *Adlercreutzia*, which are increasingly recognized for their influence on host health ^14,36,37^. Despite this, their physiological roles and molecular mechanisms remain poorly understood compared to majority population in gut microbiota. Our study provides new insights into the physiological roles of Coriobacteriia in the gut by revealing a protective function of *A. equolifaciens* against intestinal inflammation.

Previous work has suggested that BSH activity is reduced in patients with IBD. For example, Duboc et al. reported that fecal BSH activity is lower in IBD patients compared to healthy individuals^38^, this is consisntent with our study (Fig. 7). Moreover, certain probiotics such as *Lactiplantibacillus plantarum* AR113 alleviate DSS colitis in a BSH-dependent manner, as deletion of BSH-encoding genes (bsh1, bsh3) abolished protective effects^39^. These findings underscore the importance of BSH in shaping bile acid pools and modulating intestinal inflammation. While BSH is typically considered for its role in altering bile acid profiles, our data highlight an additional role in liberating taurine—a metabolite with independent anti-inflammatory properties. Taurine is known to enhance barrier integrity of intestinal epithelium cells, inhibit TLR4/NF-κB signaling, promote mucosal healing, and modulate inflammasome activity ^40–42^. Although these pathways have been implicated in previous studies, our RNA-seq analysis did not reveal changes in canonical TLR4 or tight junction genes, suggesting that the protective effects observed here may involve distinct or downstream mechanisms related to tissue remodeling and immune suppression.

Exogenous expression of BSH in *E. coli* partially recapitulated the protective effect observed with *A. equolifaciens* JCM14811, as evidenced by the attenuation of body weight loss but not the overall disease activity index. This discrepancy may reflect differences in BSH expression levels between the recombinant *E. coli* and the native host strain, which could influence the extent of bile acid deconjugation in the gut. In addition, intrinsic properties of *E. coli* itself, such as its metabolic capacity or interactions with the host immune system, may have modulated the disease phenotype under DSS treatment, thereby confounding the impact of heterologous BSH activity. Generation of a *bsh* deletion mutant in *A. equolifaciens* remains technically challenging due to the lack of established genetic manipulation tools, limiting direct assessment of the contribution of AeBSH to colitis attenuation.

AeBSH exhibited both high catalytic activity and remarkable stability, retaining activity at elevated temperatures (up to 60 °C) and during long-term storage at 4 °C (Fig. 6F). This combination of stability and activity suggests that AeBSH achieves a balance between structural rigidity and functional flexibility. Such a balance may be critical not only for efficient catalysis but also for maintaining the structural homogeneity required for high-resolution cryo-EM analysis. AeBSH remain active in the high TCA concentration such as 250 mM while BlBSH lose the activity in the concentration higher than 4 mM (Fig. 5C, D). The surfactant effect of TCA might cause the denature of proteins in high concentration. It is considered that AeBSH remain active outside of cytosol and release taurine even in high bile acids concentration. It is reported that the BSHs of *Bacteroides* are encapsuled in their membrane vesicles and remain active after released from the cells ^43^. It might be possible that AeBSH is released and work in the similar manner. Although *Adlercreutzia* is a low-abundance genus in the intestinal tract, it may represent a functionally important minority population that plays a key role in bile acid reabsorption and secondary bile acid production within the gut. These features collectively explain the superior catalytic efficiency of this BSH and highlight its potential as a robust biocatalyst for probiotic and pharmaceutical applications.

To identify the structural determinants underlying the high activity of AeBSH, we generated a series of chimeric mutants based on the corresponding regions of BlBSH. Replacement of residues 126–140 (Chimera loop 126–140) resulted in a decreased Km value, suggesting improved substrate binding affinity. One possible explanation is that bulky residues within this region, including Tyr136 in AeBSH, partially restrict substrate access to the active site, whereas substitution with the corresponding BlBSH sequence alleviates steric hindrance and facilitates substrate binding. Chimera C23S-E24F also exhibited a reduced Km, indicating enhanced substrate binding. Because Tyr26 is oriented toward the substrate-binding pocket, alterations in this region may influence substrate recognition. In contrast, the decrease in kcat observed for this mutant suggests that residues at positions 23 and/or 24 contribute to catalytic turnover, indicating that substrate binding affinity and catalytic efficiency are governed by distinct structural determinants. In contrast, substitution of Trp179 with phenylalanine (Chimera W179F) had only a minor effect on enzyme kinetics, suggesting that this residue is not a major determinant of substrate binding or catalysis. The most pronounced effect was observed for Chimera loop 189–215, in which residues 189–215 were replaced with the corresponding BlBSH sequence. This mutant showed markedly reduced activity, suggesting that this region plays an essential role in maintaining AeBSH function. Structural analysis indicated that Phe208 is located at the tetramerization interface, while His189 forms an intersubunit stacking interaction between adjacent monomers. These interactions are likely important for maintaining the tetrameric assembly, and their disruption may reduce structural stability, ultimately leading to the loss of enzymatic activity. Consistent with this hypothesis, Tycho analysis revealed reduced thermal stability of Chimera loop 189–215 compared with the wild-type enzyme. These findings suggest that tetramer formation is critical for maintaining both the structural stability and catalytic activity of AeBSH. These results collectively suggest that the exceptional activity of AeBSH depends not only on active-site architecture but also on the maintenance of a stable tetrameric structure.

Consistent with previous metagenomic studies reporting a lower abundance of bile salt hydrolase (BSH) genes in IBD patients ^44^, we observed a significant reduction in the overall abundance of BSH genes in UC patients. These findings suggest that the loss of BSH activity is associated not only with the presence of UC but also with disease extent. Several studies indicated that the composition of BSHs changed in IBD patients ^44,45^. In our analysis, we further found that *Adlercreutzia* BSH genes were similarly reduced in UC patients and exhibited a stepwise decline and the relative abundance in total BSH was decreased in E2 and E3 disease extent (Fig. 7 C ‒ F). Thus, it is considered that *Adlercreutzia* BSH is related to the disease extent of UC. However, the short-read metagenomic approach used in the referenced study did not permit confident assignment of the *A. equolifaciens* BSH gene at the species level.

Our biochemical analyses identified *A. equolifaciens* BSH as a highly active bile salt hydrolase, raising the possibility that the lower abundance of BSH genes within the *Adlercreutzia* lineage contributes disproportionately to the altered bile acid metabolism observed in UC. Although the current short-read metagenomic analysis did not permit confident assignment of BSH genes to *A. equolifaciens* at the species level, the concordance between our experimental findings and the human metagenomic data supports a potential role for *A. equolifaciens* BSH in maintaining intestinal bile acid homeostasis.

We showed that the microbial community at the fecal surface mirrors that of the colonic mucosal layer in mice. Fecal swab sampling thus represents a simple and noninvasive approach to interrogate mucosa-associated microbiomes, in contrast to destructive tissue dissection. Consistent with previous reports that fecal surface mucus resembles colonic mucus ^12^, our findings suggest that this niche captures both host-derived and microbiota-derived information from the mucosal interface. While numerous studies have underscored the critical roles of gut microbes in host physiology, minor taxa with potential functional relevance may be masked by homogenization of bulk fecal material during conventional microbiome profiling. Spatially resolved sampling strategies, such as those targeting the fecal surface, may enable the detection of such low-abundance populations and provide new insights into host–microbe interactions.

In this study, we employed a gnotobiotic mouse model colonized only with *A. equolifaciens* and *M. gnavus*. Although this reductionist approach enabled us to dissect the direct contribution of these strains, it remains an artificial system. In a more complex microbial community, cross-feeding and interspecies interactions may substantially alter the metabolic outputs. Future studies using synthetic microbial communities or more complex microbiota settings will be required to validate and extend these findings ^46^.

Deconjugation by BSH is an important initial step in the microbial production of secondary bile acids ^28^. Several secondary bile acids, including LCA, UDCA, and DCA, were detected in the cecal contents of mice in this study, with higher levels observed in mice co-colonized with *A. equolifaciens* and *M. gnavus* (Fig. 4E). Previous studies have reported that secondary bile acids can either attenuate or exacerbate DSS-induced colitis, depending on the bile acid types and experimental conditions ^47–49^. However, the levels of these secondary bile acids in our study were relatively low, particularly that of LCA (approximately 1 nmol/g dry cecal content). Although the potential contributions of secondary bile acids cannot be completely excluded, these findings suggest that their involvement in the protective effects of *A. equolifaciens* may be limited.

Inflammatory bowel diseases are chronic disorders associated with dysregulated mucosal immunity and altered gut microbiota composition. Several bacteria with therapeutic potential have been identified ^50,51^. However, the stable colonization of probiotic bacteria in the human gut remains a challenge ^52–54^. Our study suggests that certain commensals such as *A. equolifaciens*, which require co-factors for engraftment, may still exert strong anti-inflammatory effects if appropriately paired with supporting strains. These findings may inform future microbiota-based therapeutic strategies that leverage defined consortia to restore mucosal homeostasis in IBD.

## Materials and Methods

### Mucosal surface microbes sampling and DNA extraction

C57BL/6 male mice (8 weeks old) fed with CE-2 diet were used for mucosal surface microbes sampling. Mucosal surface microbes of mice feces and colonic pellet mucosal surface were sampled by sterilized swabs premoistened with TE10 buffer (10 mM Tris-HCl, 10 mM EDTA, pH 8) and resuspended in TE10 buffer using modified protocol of previous study ^55^. The mucosal suspension were added with 10% (w/v) SDS and made final concentration as 1% (w/v) SDS/TE10. 300 µl of the suspension were mixed with 300 µl of phenol/chloroform/isoamyl alcohol (25:24:1; Nakalai Tesque) and used for downstream DNA extraction. Fecal samples and colonic pellets were prepared as follows. First, samples were lyophilized using a VD-800R lyophilizer (TAITEC) for at least 18 h. Freeze-dried fecal material (10 mg) was suspended in 300 µl of 1% (w/v) SDS/TE buffer (10 mM Tris–HCl, 1 mM EDTA, pH 8.0) and mixed with 300 µl of phenol/chloroform/isoamyl alcohol. The suspension of all samples was homogenized with both 3.0 mm and 0.1 mm zirconia beads using a ShakeMaster® NEO homogenizer (Biomedical Science, Tokyo, Japan) for 15 min at 1,500 × g. The homogenate was then centrifuged at maximum speed for 10 min, and 200 µl of the aqueous phase was collected for DNA extraction. DNA was purified using the automated GENE PREP STAR PI-480 system (Kurabo Industries Ltd.) according to the manufacturer’s instructions.

## Microbiome analysis

### Microbiome 16S rRNA gene sequencing

Bacterial 16S rRNA gene sequencing was performed using the MiSeq platform as previously described ^55^. Briefly, the V1–V2 regions of the 16S rRNA gene were amplified from extracted DNA using universal primers (27Fmod/338R) containing sequencing adapter overhangs. PCR amplification was carried out using Tks Gflex DNA polymerase under standard conditions. Amplicons were purified using Agencourt AMPure XP, followed by a second PCR to incorporate sample-specific barcodes and sequencing adapters. Libraries were pooled at equimolar concentrations and sequenced using 2 × 300 bp paired-end reads.

### Analysis of microbiome profiles

Sequencing reads were processed using standard pipelines as previously described ^55^. Paired-end reads were merged using FLASH, followed by quality filtering to remove low-quality and length-aberrant sequences. To normalize sequencing depth across samples, reads were rarefied to an equal number per sample. Downstream microbiome analyses were performed using QIIME (v1.9.1)^56^, including operational taxonomic unit (OTU) clustering at 97% sequence identity and taxonomic assignment.

### Bacteria culture

*A. equolifaciens* was cultured in Gifu Anaerobic Medium (GAM; Shimadzu Corp.) supplemented with 0.5% (w/v) L-arginine (pH adjusted to 7.0 with HCl). Cultures were inoculated at 1:100 from pre-cultures and incubated at 37 °C for 24 h under anaerobic conditions using AnaeroPack gas-generating systems (Mitsubishi Gas Chemical). *M. gnavus* was cultured in GAM under the same inoculation and anaerobic incubation conditions as *A. equolifaciens*. For gnotobiotic mice experiment, *E. coli* was cultured in lysogeny broth Lennox (Nacalai Tesque, Inc.) from a single colony picked from LB agar plates containing 50 mg/L kanamycin. Cultures were incubated at 37 °C for 12 h with shaking at 180 rpm under aerobic conditions. For BSH purification, E. coli was cultured in lysogeny broth Mirror (BD Ltd.) from a single colony picked from LB agar plates containing 100 mg/L ampicillin. Cultures were incubated at 37 °C for 12 h with shaking at 180 rpm under aerobic conditions.

### Gnotobiotic mice experiment

Germ free mice or gnotobiotic C57BL/6 female mice (4–7 weeks old) were maintained in flexible film isolators under germ-free conditions and fed with AIN93G diet (Research diets Inc.) and sterilized water. Mice were colonized by oral gavage with bacterial suspension (10^8 CFU/ml).

### DSS colitis experiment

Experimental colitis was induced by providing 1.5% (w/v) dextran sulfate sodium (DSS; MP Biomedicalsas) in sterile drinking water. The DSS solution was filter-sterilized prior to aseptic transfer into the isolators. Mice were monitored daily for body weight, stool consistency, and visible blood in feces for 5-7 days. Disease severity was quantified using the disease activity index (DAI), calculated as the mean of three subscores: body weight loss, bloody stool, and diarrhea. Body weight loss was scored as 0, <1%; 1, <5%; 2, <10%; 3, ∼15%; 4, <20%; and 5, death. Bloody stool was scored as 0, normal; 1, occasional bloody stool; 2, approximately half of the feces containing blood; 3, all feces slightly red; 4, all feces bloody or absence of feces; and 5, very weak or dead. Diarrhea was scored as 0, normal; 1, occasional soft feces; 2, soft feces; 3, soft feces accompanied by diarrhea or all feces very soft; 4, almost all feces diarrheal or absence of feces; and 5, very weak or dead.

### Mass spectrometry imaging

The fresh frozen blocks were cryo-sectioned into 20 µm thick slices in −20°C-cooled cryostat (CM1950; Leica) and mounted on conductive double-sided tape attached to ITO glass slides (Matsunami Glass) for MALDI-MSI. The sections were dehydrated in a 50-ml conical tube containing silica gel at ambient temperature. After drying, these sections were preserved at -80°C until further analysis. Vacuum sublimation for matrix application was carried out using iMLayer (Shimadzu Corp.). A 0.7 µm-thick 9AA (Merck) layer was deposited at 220°C in vacuo on tissue sections and recrystallized by methanol vapor. The samples were immediately measured. Matrix-assisted laser desorption/ionization-mass spectrometry imaging (MALDI-MSI) analysis was performed on iMScope QT (Shimadzu Corp.) equipped with a 1-kHz Nd: YAG laser (λ = 355 nm). The laser spot size was approximately 25 µm, and each pixel was irradiated 80 times at a repetition rate of 1 kHz. For m/z calibration, DHB (Merck) was used. Mass spectra were acquired in the m/z range from 100 to 150 at a negative mode. In the imaging experiment, the interval of data points was 20 or 10 µm in the lateral and axial directions. After measurement, the IMDX file was analyzed using the analysis software IMAGEREVEAL (version 1.30, Shimadzu Corp.).

To obtain bright field image, Hematoxylin and Eosin (HE) staining were performed in the same slide after MALDI-MSI experiments, the sections were washed with acetone to remove the matrix. Then, the standard histological staining steps were performed. The sections were immersed in Hematoxylin solution for 1 min. Next, these sections were washed with water for 1 min. After staining the eosin solution for 2 seconds, these sections were washed with water for 1 minute and immersed in ethanol for 1 minute for dehydration. This dehydration was repeated three times. Finally, the sections were covered by coverslips with PathoMount. These images were taken using an all-in-one microscope (Keyence, Osaka, Japan).

### FISH stain and microscopy observation

C57BL/6 male mice (8 weeks old) fed with CE-2 diet were used for FISH staining. FISH staining was performed base on previous study ^57^. Briefly, sections were deparaffinized and incubated with FISH probes (1 µM) and hybridization buffer (0.9 M NaCl, 20 mM Tris-HCl [pH 7.4], 0.01% sodium dodecyl sulfate, 10% formamide) in 50℃ for 18 hrs. After that, slides were incubated in wash buffer in 50℃ for 15 minutes, and washed by PBS three time. DNA and mucus were stained by 10 µg/ml DAPI and 20 µg/ml WGA in in PBS in the dark for 1 hr at 4℃. Finally, the slides were washed by PBS, slightly dried, mounted by Vectashield mounting medium. Microscopy observation were performed by LSM900 (Carl Zeiss).

Construction of wild-type and chimeric BSH expression plasmids

The expression vector pET-21b was used for protein expression. The recombinant proteins were engineered to contain a C-terminal His₆-tag for purification. The coding sequence of AeBSH was amplified from JCM 14811^T^ genomic DNA using primers AeBSH_Fw / AeBSH_Rv. The vector was amplified using primers Histag_pET21b_Fw / ATG_pET21b_Rv. The BlBSH coding sequence was chemically synthesized by

Eurofins Genomics with codon optimization for *E. coli* expression. BlBSH fragment was amplified with primers BlBSH_Fw / BlBSH_Rv for assembly. Chimeric AeBSH constructs were generated by PCR using primers AeBSH_Fw / AeBSH_Rv with the combination with primer sets AeBSH_A_Fw / AeBSH_A_Rv (loop126-140), AeBSH_B_Fw / AeBSH_B_Rv (C23S-E24F), AeBSH_C_Fw / AeBSH_C_Rv (W179F), and AeBSH_D_Fw / AeBSH_D_Rv (loop 189-215), which contain sequence overlaps incorporating the corresponding regions from BlBSH. PCR fragments were designed with 20-25 bp overlapping sequences and assembled into the linearized pET-21b vector using the NEBuilder HiFi DNA Assembly Master Mix (New England Biolabs) according to the manufacturer’s instructions. The assembled plasmids were transformed into Escherichia coli DH5α (TOYOBO), and plasmid DNA was purified using a miniprep kit (Qiagen). All constructs were verified by Sanger sequencing.

### Protein purification

His-tagged proteins were expressed in *E. coli* Rosetta 2(DE3) cells (Merck) harboring the expression plasmid. Transformants were cultured in LB medium supplemented with 100 µg/mL ampicillin at 37°C until the culture reached an OD600 of 0.4. Protein expression was induced by the addition of Isopropyl β-D-1-thiogalactopyranoside (IPTG, 50 µM for WT AeBSH and its chimera proteins, 500 µM for BlBSH), and the cultures were further incubated at 18°C overnight. Cells were harvested by centrifugation at 3000 g, 20 minutes, 4°C. Cell pellets were resuspended in 25 ml wash buffer consisting of 50 mM Tris-HCl (pH 7.6), 300 mM NaCl, 10 mM imidazole, and 2.5 mM tris(2-carboxyethyl)phosphine (TCEP), and disrupted by sonication on ice using a Sonifier 250 (Branson) (duty cycle 50%, output control 4; 1 min on/2 min off, ×5, two cycles with a 4–5 min interval). Cell debris was removed by centrifugation 3000 g, 15 minutes at 4°C for 3 times, and the supernatant was collected. At the same time, Ni-NTA agarose beads (Qiagen) were washed three times with wash buffer. The clarified lysate was then applied to the Ni-NTA agarose beads, and glycerol was added to a final concentration of 6% (v/v). The mixture was incubated at 4°C with gentle rotation for 1 h to allow binding. After binding, the supernatant was removed, and the agarose beads were washed three times with 10 mL of wash buffer containing 6% (v/v) glycerol in an Econo-Pac® chromatography column (Bio-Rad). Bound proteins were eluted with elution buffer consisting of 150 mM Tris-HCl (pH 7.6), 300 mM NaCl, 150 mM imidazole, 10% (v/v) glycerol, and 2.5 mM TCEP. Eluted fractions containing the target protein were pooled based on Bradford colorimetric analysis. The pooled fractions were concentrated using an Amicon Ultra centrifugal filter unit (30 kDa molecular weight cutoff; Sigma-Aldrich). Protein purity was assessed by SDS-PAGE.

### BSH deconjugation assay

The enzyme kinetics and deconjugation activity of BSHs were measured using a method modified from a previous study ^24^. TCA and BSHs were prepared in PBS buffer containing 10 mM TCEP and 5% glycerol. BSHs were added to the reaction mixture at a final concentration of 0.75 µM. Both TCA and BSH solutions were preincubated at 37°C, and the reaction was initiated by adding BSHs to the TCA solution. At each time point, 20 µL of the reaction mixture was quenched with 20 µL of 15% (w/v) trichloroacetic acid. The samples were centrifuged at 1,500 × g for 5 min. Subsequently, 10 µL of the supernatant was mixed with 190 µL of ninhydrin colorimetric reagent (15 mL of 1% ninhydrin in 0.5). Taurine solutions were used to generate a standard curve. The reaction mixtures were heated at 100°C for 18 min and then cooled at 4°C for at least 20 min. Absorbance at 570 nm was measured using a Varioskan LUX plate reader (Thermo Fisher Scientific). Samples exceeding the range of the standard curve were diluted with distilled water prior to measurement. Kinetic parameters (kcat and Km) were determined by fitting the data to the Michaelis–Menten equation using GraphPad Prism.

### Metabolome analysis

CE–TOFMS-based metabolome analysis was performed as previously described with minor modifications ^58^. Cecal contents from gnotobiotic mice were lyophilized using a VD-800R lyophilizer (TAITEC) for at least 18 h. After that, 10 mg of each sample was weighed and mixed with four 3-mm zirconia beads, approximately 100 mg of 0.1-mm zirconia beads, and 500 μL of methanol. The samples were homogenized for 5 min using a Shake Master NEO (Biomedical Science). Subsequently, 500 μL of chloroform and 200 μL of Milli-Q water containing internal standards (200 μM each of methionine sulfone, D-camphor-10-sulfonic acid [CSA], and 2-(N-morpholino)ethanesulfonic acid) were added, followed by further homogenization for 5 min using the Shake Master NEO. The homogenates were centrifuged at 20,000 × g for 10 min at 4°C, and 300 μL of the upper aqueous methanol layer was transferred to an ultrafiltration filter (molecular weight cutoff, 5,000 Da; Human Metabolome Technologies). The samples were centrifuged overnight at 9,100 × g at 4°C. The resulting filtrates were concentrated for 3 h using a refrigerated centrifugal concentrator (LABCONCO). The dried residues were reconstituted in 50 μL of Milli-Q water containing reference compounds (200 μM each of 3-aminopyrrolidine and trimesate). The extracted metabolites were analyzed by CE-TOFMS (Agilent) in both positive and negative ionization modes. For the analysis of anionic metabolites, the samples were diluted twofold with Milli-Q water prior to measurement.

Bile acid analysis was performed using LC-QqQMS according to a previously published protocol with minor modifications ^59^. Two 3-mm zirconia beads and 300 μL of 50% methanol containing internal standards (400 nM reserpine and 20 μM CSA) were added to each sample. The samples were homogenized for 10 min at 1,500 rpm using a Shake Master NEO (Bio Medical Science, Japan), followed by centrifugation at 20,400 × g for 30 min at 25°C. The resulting supernatants were collected and subjected to bile acid analysis using LC-QqQMS (Agilent).

### Cryo-EM sample preparation and data collection

The Ni-NTA-purified protein was further purified by size-exclusion chromatography on a Superdex 200 Increase 10/300 column (GE Healthcare). The tetrameric peak fractions were concentrated to approximately 5 mg/mL. The concentrated protein was applied to freshly glow-discharged Au 200-mesh R1.2/1.3 grids (Quantifoil) using a Vitrobot Mark IV (FEI) at 4°C and 100% humidity, with a waiting time of 10 s and a blotting time of 4 s. The grids were subsequently plunge-frozen in liquid ethane and stored in liquid nitrogen.

Cryo-EM data were collected using a Titan Krios G4 microscope (Thermo Fisher Scientific) operated at 300 kV and equipped with a K3 Summit direct electron detector (Gatan) and a BioQuantum GIF energy filter (slit width, 25 eV) (The University of Tokyo, Japan). Movies were recorded at a nominal magnification of 105,000×, corresponding to a calibrated pixel size of 0.83 Å, with a total dose of approximately 63.8 e⁻/Å² over 64 frames. Data were automatically acquired using EPU software (Thermo Fisher Scientific), with a defocus range of −0.8 to −1.6 μm.

### Image processing

Image processing was performed using the cryoSPARC v4.4.0 software platform. A total of 980 movies were processed and further analyzed. A total of 862,765 particles were automatically picked and subjected to several rounds of heterogeneous refinement. The selected particles were further processed by per-particle CTF refinement and Reference-based motion correction. The final particle set was subjected to non-uniform refinement. The overall resolution was determined according to the Fourier shell correlation (FSC) = 0.143 criterion. Local resolution was estimated using cryoSPARC.

### Model building and validation

The initial template was derived from the BlBSH structure (PDB identifier: 2HEZ), followed by manual model building with COOT. The model was refined using Phenix real-space refinement with secondary-structure restraints. Cryo-EM density maps and molecular graphics were generated using UCSF ChimeraX.

### Thermal stability analysis

The thermal stabilities of Ni-NTA-purified proteins were assessed by nano differential scanning fluorimetry (nanoDSF) using a Tycho NT.6 instrument (NanoTemper Technologies).

### Construction of the BSH reference dataset

A comprehensive BSH reference dataset was constructed using RefSeq protein sequences, with modifications to a previously published method ^44^. A total of 5,777 protein sequences annotated as choloylglycine hydrolase or related BSH enzymes were retrieved from the NCBI RefSeq database. Sequences were clustred CD-HIT (v4.8.1) ^60^ with a 95% amino acid sequence identity threshold, resulting in 1,161 non-redundant sequences. The experimentally characterized AeBSH sequence was then manually added to the dataset. To eliminate non-BSH homologs, seven sequences lacking the conserved catalytic N-terminal cysteine residue, which is essential for BSH activity, were excluded. This filtering step yielded a curated reference dataset consisting of 1,155 BSH protein sequences. To improve the representation of the genus *Adlercreutzia*, six additional BSH homologs from *Adlercreutzia* species were manually retrieved from the NCBI RefSeq database and incorporated into the final reference dataset, resulting in a final refence data base of 1,161 protein sequences. Multiple sequence alignment of the final dataset was performed using MAFFT (v7.526) with default parameters ^61^.

### Shotgun metagenome analysis of BSH genes

Publicly available shotgun metagenomic sequencing data from a Spanish inflammatory bowel disease (IBD) cohort were obtained and quality-controlled as follows; reads containing ambiguous bases (N) were removed using SeqKit (v2.10.0)^62^, and the remaining reads were synchronized using the BBMap (v39.06) repair.sh utility^63^, with singleton reads excluded from subsequent processing. Adapter sequences were trimmed using Trimmomatic (v0.39)^64^ with an MGI DNBSEQ adapter FASTA file containing the forward sequence 5’-AAGTCGGAGGCCAAGCGGTCTTAGGAAGACAA-3’ and the reverse sequence 5’-AAGTCGGATCGTAGCCATGTCGTTCTGTGAGCCAAGGAGTTG-3’, using the parameters ILLUMINACLIP:2:30:10. Reads shorter than 50 bases after trimming were discarded, and only paired reads were retained. Host-derived reads were subsequently removed using Hostile (v2.0.2)^65^ with human-t2t-hla reference index, with the --reorder option enabled to preserve read order.

A custom BSH reference package was constructed from the reference dataset described aboce using GraftM (v0.12.2)^66^. Taxonomic annotations were obtained from the NCBI Taxonomy database using TaxonKit and a taxonomy dump downloaded on July 6, 2026. Organism names associated with the reference proteins were mapped to NCBI taxonomy identifiers using taxonkit name2taxid. Taxonomic lineages were retrieved using taxonkit lineage and formatted into seven ranks (superkingdom, phylum, class, order, family, genus, and species) using taxonkit reformat. The reference BSH amino acid sequences, their corresponding precomputed multiple sequence alignment, and a tab-delimited taxonomy file were supplied to `graftM create` using the ‘--sequences’, ‘--alignment’, and ‘--taxonomy’ options, respectively. Quality-controlled, host-depleted paired-end metagenomic reads were screened using ‘graftM graft’ with the custom BSH reference package. Forward and reverse reads were supplied using the ‘--forward’ and `--reverse` options, respectively, and the input sequence type was specified as nucleotide (`--input_sequence_type nucleotide`). Searches were performed using DIAMOND (`--search_method diamond`) to identify putative BSH-encoding reads based on sequence similarity to the reference proteins. BSH gene abundance was calculated from graftM-assigned reads and normalized as reads per million (RPM). The abundances of total BSH genes and BSH genes assigned to the genus *Adlercreutzia* were compared between healthy controls and patients with UC. Statistical analyses were performed to compare BSH abundance between healthy controls and patients with ulcerative colitis, and among UC patients with different disease extents (proctitis, left-sided colitis, and extensive colitis).

## Statistical analyses and graphs

Statistical analyses were performed using R, and graphs were generated using GraphPad Prism.

## Ethics statement

Conventional mice experiments were approved by Keio University (approval number 14068-(2), 14068-(3)). Gnotobiotic mice were approved by University of Tsukuba (approval number 22-234, 23-182, 24-44). All mice experiments were conducted in accordance with the guidelines of each institution.

Recombinant DNA experiments, including chromosomal integration of the AeBSH gene into *Escherichia coli* and recombinant AeBSH protein expression in *E. coli*, were approved by Institute for Advanced Biosciences, Keio University (approval number 55) and University of Tsukuba (approval number 240113) respectively, and conducted in accordance with institutional biosafety guidelines of each institution.

## Data availability

The datasets generated in this study will be made publicly available upon publication of the peer-reviewed article.

## Acknowledgements

We thank Ms. Mitsuko Komatsu, Ms. Noriko Kagata, Ms. Maho Nakamaru, Mr. Hiromitsu Yamamoto, Ms. Yu Obana, Mr. Tatsuji Takahashi, and Mr. Satoshi Ohnawa for technical assistance with the experiments; Prof. Satoshi Tsuneda, Prof. Yoshifumi Osaka, Prof. Justin L. Sonnenburg, and Prof. K.C Huang for guidance and technical support with fluorescence in situ hybridization (FISH); and Dr. Satoshi Yuzawa for guidance on protein purification. This work was supported by Yamagata Prefectural Government and the City of Tsuruoka; JSPS KAKENHI Grant-in-Aid for Early-Career Scientists (Grant numbers JP20K16251 and JP23K14523 to J.Y.), Grant-in-Aid for Scientific Research (A) (Grant number JP26H02318 to S.F.); JST ERATO (Grant numbers JPMJER1502 to N.N. and JPMJER1902 to S.F.); AMED (Grant number P21zf0127001 to S.F.); the MEXT Promotion of Development of a Joint Usage / Research System Project: Coalition of Universities for Research Excellence Program (CURE) (Grant number JPMXP1323015484 to J.Y); the Hirose Foundation (J.Y.); the research grant for young researchers from the Institute for Fermentation, Osaka (Grant number Y-2025-2-042 to J.Y.), Life Science Research Grants of Takeda Science Foundation (J.Y.).

## Reference

1. Belkaid, Y., and Segre, J.A. (2014). Dialogue between skin microbiota and immunity. Science 346, 954–959. 10.1126/science.1260144.

2. Rooks, M.G., and Garrett, W.S. (2016). Gut microbiota, metabolites and host immunity. Nat Rev Immunol 16, 341–352. 10.1038/nri.2016.42.

3. Iliev, I.D., Ananthakrishnan, A.N., and Guo, C.J. (2025). Microbiota in inflammatory bowel disease: mechanisms of disease and therapeutic opportunities. Nat Rev Microbiol 23, 509–524. 10.1038/s41579-025-01163-0.

4. Furusawa, Y., Obata, Y., Fukuda, S., Endo, T.A., Nakato, G., Takahashi, D., Nakanishi, Y., Uetake, C., Kato, K., Kato, T., et al. (2013). Commensal microbe-derived butyrate induces the differentiation of colonic regulatory T cells. Nature 504, 446–450. 10.1038/nature12721.

5. Lamas, B., Richard, M.L., Leducq, V., Pham, H.P., Michel, M.L., Da Costa, G., Bridonneau, C., Jegou, S., Hoffmann, T.W., Natividad, J.M., et al. (2016). CARD9 impacts colitis by altering gut microbiota metabolism of tryptophan into aryl hydrocarbon receptor ligands. Nat Med 22, 598–605. 10.1038/nm.4102.

6. Hang, S., Paik, D., Yao, L., Kim, E., Trinath, J., Lu, J., Ha, S., Nelson, B.N., Kelly, S.P., Wu, L., et al. (2019). Bile acid metabolites control TH17 and Treg cell differentiation. Nature 576, 143–148. 10.1038/s41586-019-1785-z.

7. Atarashi, K., Tanoue, T., Ando, M., Kamada, N., Nagano, Y., Narushima, S., Suda, W., Imaoka, A., Setoyama, H., Nagamori, T., et al. (2015). Th17 Cell Induction by Adhesion of Microbes to Intestinal Epithelial Cells. Cell 163, 367–380. 10.1016/j.cell.2015.08.058.

8. Goto, Y., Obata, T., Kunisawa, J., Sato, S., Ivanov, I.I., Lamichhane, A., Takeyama, N., Kamioka, M., Sakamoto, M., Matsuki, T., et al. (2014). Innate lymphoid cells regulate intestinal epithelial cell glycosylation. Science 345, 1254009. 10.1126/science.1254009.

9. Nishino, K., Nishida, A., Inoue, R., Kawada, Y., Ohno, M., Sakai, S., Inatomi, O., Bamba, S., Sugimoto, M., Kawahara, M., et al. (2018). Analysis of endoscopic brush samples identified mucosa-associated dysbiosis in inflammatory bowel disease. J Gastroenterol 53, 95–106. 10.1007/s00535-017-1384-4.

10. Swidsinski, A., Weber, J., Loening-Baucke, V., Hale, L.P., and Lochs, H. (2005). Spatial organization and composition of the mucosal flora in patients with inflammatory bowel disease. J Clin Microbiol 43, 3380–3389. 10.1128/JCM.43.7.3380-3389.2005.

11. Li, H., Limenitakis, J.P., Fuhrer, T., Geuking, M.B., Lawson, M.A., Wyss, M., Brugiroux, S., Keller, I., Macpherson, J.A., Rupp, S., et al. (2015). The outer mucus layer hosts a distinct intestinal microbial niche. Nat Commun 6, 8292. 10.1038/ncomms9292.

12. Fancy, N., Nitin, Kniffen, D., Melvin, M., Kazemian, N., Sadeghi, J., Letef, C.A., D’Aloisio, L., Copp, A.G., Inaba, R., et al. (2024). Fecal-adherent mucus is a non-invasive source of primary human MUC2 for structural and functional characterization in health and disease. J Biol Chem 300, 105675. 10.1016/j.jbc.2024.105675.

13. Bergstrom, K., Shan, X., Casero, D., Batushansky, A., Lagishetty, V., Jacobs, J.P., Hoover, C., Kondo, Y., Shao, B., Gao, L., et al. (2020). Proximal colon-derived O-glycosylated mucus encapsulates and modulates the microbiota. Science 370, 467–472. 10.1126/science.aay7367.

14. Shaw, K.A., Bertha, M., Hofmekler, T., Chopra, P., Vatanen, T., Srivatsa, A., Prince, J., Kumar, A., Sauer, C., Zwick, M.E., et al. (2016). Dysbiosis, inflammation, and response to treatment: a longitudinal study of pediatric subjects with newly diagnosed inflammatory bowel disease. Genome Med 8, 75. 10.1186/s13073-016-0331-y.

15. Ning, L., Zhou, Y.L., Sun, H., Zhang, Y., Shen, C., Wang, Z., Xuan, B., Zhao, Y., Ma, Y., Yan, Y., et al. (2023). Microbiome and metabolome features in inflammatory bowel disease via multi-omics integration analyses across cohorts. Nat Commun 14, 7135. 10.1038/s41467-023-42788-0.

16. Orejudo, M., Gómez, M.J., Riestra, S., Rivero, M., Gutiérrez, A., Rodríguez-Lago, I., Fernández-Salazar, L., Ceballos, D., Benítez, J.M., Aguas, M., et al. (2025). Exploration of fecal microbiota in newly diagnosed patients with inflammatory bowel disease using shotgun metagenomics. Front Cell Infect Microbiol 15, 1595884. 10.3389/fcimb.2025.1595884.

17. Nagata, N., Wei, R., Kaneko, G., Nishijima, S., Aoki, R., Kojima, Y., Tamura, Y., Sugiyama, M., Hamabata, T., Nakagawa, T., et al. (2026). Opposing microbiome-mediated axes link modifiable lifestyles to health and chronic diseases. Nat Med. 10.1038/s41591-026-04744-5.

18. Kamphuis, J.B.J., Mercier-Bonin, M., Eutamène, H., and Theodorou, V. (2017). Mucus organisation is shaped by colonic content; a new view. Sci Rep 7, 8527. 10.1038/s41598-017-08938-3.

19. Duncan, K., Carey-Ewend, K., and Vaishnava, S. (2021). Spatial analysis of gut microbiome reveals a distinct ecological niche associated with the mucus layer. Gut Microbes 13, 1874815. 10.1080/19490976.2021.1874815.

20. Jakobsson, H.E., Rodriguez-Pineiro, A.M., Schutte, A., Ermund, A., Boysen, P., Bemark, M., Sommer, F., Backhed, F., Hansson, G.C., and Johansson, M.E. (2015). The composition of the gut microbiota shapes the colon mucus barrier. EMBO Rep 16, 164–177. 10.15252/embr.201439263.

21. Chassaing, B., Aitken, J.D., Malleshappa, M., and Vijay-Kumar, M. (2014). Dextran sulfate sodium (DSS)-induced colitis in mice. Curr Protoc Immunol 104, 15.25.11-15.25.14. 10.1002/0471142735.im1525s104.

22. Kim, Y.G., Sakamoto, K., Seo, S.U., Pickard, J.M., Gillilland, M.G., Pudlo, N.A., Hoostal, M., Li, X., Wang, T.D., Feehley, T., et al. (2017). Neonatal acquisition of *Clostridia* species protects against colonization by bacterial pathogens. Science 356, 315–319. 10.1126/science.aag2029.

23. Tanoue, T., Nagayama, M., Roochana, A.J.A., Zimmerman, S., Ashenberg, O., Jain, T., Igarashi, R., Sasajima, S., Takeshita, K., Hetherington, N., et al. (2026). Microbiota-mediated induction of beige adipocytes in response to dietary cues. Nature. 10.1038/s41586-026-10205-3.

24. Adhikari, A.A., Seegar, T.C.M., Ficarro, S.B., McCurry, M.D., Ramachandran, D., Yao, L., Chaudhari, S.N., Ndousse-Fetter, S., Banks, A.S., Marto, J.A., et al. (2020). Development of a covalent inhibitor of gut bacterial bile salt hydrolases. Nat Chem Biol 16, 318–326. 10.1038/s41589-020-0467-3.

25. Shimizu, M., Zhao, Z., Ishimoto, Y., and Satsu, H. (2009). Dietary taurine attenuates dextran sulfate sodium (DSS)-induced experimental colitis in mice. Adv Exp Med Biol 643, 265–271. 10.1007/978-0-387-75681-3_27.

26. Ishii, N., Nakahigashi, K., Baba, T., Robert, M., Soga, T., Kanai, A., Hirasawa, T., Naba, M., Hirai, K., Hoque, A., et al. (2007). Multiple high-throughput analyses monitor the response of E. coli to perturbations. Science 316, 593–597. 10.1126/science.1132067.

27. Ridlon, J.M., Wolf, P.G., and Gaskins, H.R. (2016). Taurocholic acid metabolism by gut microbes and colon cancer. Gut Microbes 7, 201–215. 10.1080/19490976.2016.1150414.

28. Foley, M.H., O’Flaherty, S., Barrangou, R., and Theriot, C.M. (2019). Bile salt hydrolases: Gatekeepers of bile acid metabolism and host-microbiome crosstalk in the gastrointestinal tract. PLoS Pathog 15, e1007581. 10.1371/journal.ppat.1007581.

29. Tsukimi, T., Obana, N., Shigemori, S., Arakawa, K., Miyauchi, E., Yang, J., Song, I., Ashino, Y., Wakayama, M., Soga, T., et al. (2024). Genetic mutation in *Escherichia coli* genome during adaptation to the murine intestine is optimized for the host diet. mSystems 9, e0112323. 10.1128/msystems.01123-23.

30. Takahashi, H., Yang, J., Yamamoto, H., Fukuda, S., and Arakawa, K. (2021). Complete Genome Sequence of *Adlercreutzia equolifaciens* subsp. *celatus* JCM 14811^T^. Microbiol Resour Announc 10. 10.1128/MRA.00354-21.

31. Tanaka, H., Hashiba, H., Kok, J., and Mierau, I. (2000). Bile salt hydrolase of Bifidobacterium longum-biochemical and genetic characterization. Appl Environ Microbiol 66, 2502–2512. 10.1128/AEM.66.6.2502-2512.2000.

32. Brannigan, J.A., Dodson, G., Duggleby, H.J., Moody, P.C., Smith, J.L., Tomchick, D.R., and Murzin, A.G. (1995). A protein catalytic framework with an N-terminal nucleophile is capable of self-activation. Nature 378, 416–419. 10.1038/378416a0.

33. Lodola, A., Branduardi, D., De Vivo, M., Capoferri, L., Mor, M., Piomelli, D., and Cavalli, A. (2012). A catalytic mechanism for cysteine N-terminal nucleophile hydrolases, as revealed by free energy simulations. PLoS One 7, e32397. 10.1371/journal.pone.0032397.

34. Foley, M.H., Walker, M.E., Stewart, A.K., O’Flaherty, S., Gentry, E.C., Patel, S., Beaty, V.V., Allen, G., Pan, M., Simpson, J.B., et al. (2023). Bile salt hydrolases shape the bile acid landscape and restrict Clostridioides difficile growth in the murine gut. Nat Microbiol 8, 611–628. 10.1038/s41564-023-01337-7.

35. Chand, D., Panigrahi, P., Varshney, N., Ramasamy, S., and Suresh, C.G. (2018). Structure and function of a highly active Bile Salt Hydrolase (BSH) from Enterococcus faecalis and post-translational processing of BSH enzymes. Biochim Biophys Acta Proteins Proteom 1866, 507–518. 10.1016/j.bbapap.2018.01.003.

36. Rock, R., Zhang, S., Noecker, C., and Turnbaugh, P.J. (2026). Eggerthella lenta: metabolism, pathogenesis and therapeutic implications. Nat Rev Microbiol. 10.1038/s41579-026-01344-5.

37. Astbury, S., Atallah, E., Vijay, A., Aithal, G.P., Grove, J.I., and Valdes, A.M. (2020). Lower gut microbiome diversity and higher abundance of proinflammatory genus. Gut Microbes 11, 569–580. 10.1080/19490976.2019.1681861.

38. Duboc, H., Rajca, S., Rainteau, D., Benarous, D., Maubert, M.A., Quervain, E., Thomas, G., Barbu, V., Humbert, L., Despras, G., et al. (2013). Connecting dysbiosis, bile-acid dysmetabolism and gut inflammation in inflammatory bowel diseases. Gut 62, 531–539. 10.1136/gutjnl-2012-302578.

39. Feng, X., Bu, Z., Tang, H., Xia, Y., Song, X., Ai, L., and Wang, G. (2023). Bile salt hydrolase of *Lactiplantibacillus plantarum* plays important roles in amelioration of DSS-induced colitis. iScience 26, 106196. 10.1016/j.isci.2023.106196.

40. Zheng, J., Zhang, J., Zhou, Y., Zhang, D., Guo, H., Li, B., and Cui, S. (2024). Taurine Alleviates Experimental Colitis by Enhancing Intestinal Barrier Function and Inhibiting Inflammatory Response through TLR4/NF-κB Signaling. J Agric Food Chem 72, 12119–12129. 10.1021/acs.jafc.4c00662.

41. Levy, M., Thaiss, C.A., Zeevi, D., Dohnalová, L., Zilberman-Schapira, G., Mahdi, J.A., David, E., Savidor, A., Korem, T., Herzig, Y., et al. (2015). Microbiota-Modulated Metabolites Shape the Intestinal Microenvironment by Regulating NLRP6 Inflammasome Signaling. Cell 163, 1428–1443. 10.1016/j.cell.2015.10.048.

42. Odakura, R., Seki, N., Nomura, K., Inoue, Y., Yakabe, K., Akiyama, M., Yao, T., Okano, S., Suda, W., Masuoka, H., et al. (2026). Microbiota-Taurine Pathway Links Dietary Fiber to Mucosal Healing. Gastroenterology. 10.1053/j.gastro.2026.09.028.

43. Stentz, R., Jones, E., Juodeikis, R., Wegmann, U., Guirro, M., Goldson, A.J., Brion, A., Booth, C., Sudhakar, P., Brown, I.R., et al. (2022). The Proteome of Extracellular Vesicles Produced by the Human Gut Bacteria Bacteroides thetaiotaomicron. Appl Environ Microbiol 88, e0053322. 10.1128/aem.00533-22.

44. Fu, Y., Guzior, D.V., Okros, M., Bridges, C., Rosset, S.L., Gonzalez, C.T., Martin, C., Karunarathne, H., Watson, V.E., and Quinn, R.A. (2025). Balance between bile acid conjugation and hydrolysis activity can alter outcomes of gut inflammation. Nat Commun 16, 3434. 10.1038/s41467-025-58649-x.

45. Jia, B., Park, D., Hahn, Y., and Jeon, C.O. (2020). Metagenomic analysis of the human microbiome reveals the association between the abundance of gut bile salt hydrolases and host health. Gut Microbes 11, 1300–1313. 10.1080/19490976.2020.1748261.

46. Cheng, A.G., Ho, P.Y., Aranda-Díaz, A., Jain, S., Yu, F.B., Meng, X., Wang, M., Iakiviak, M., Nagashima, K., Zhao, A., et al. (2022). Design, construction, and in vivo augmentation of a complex gut microbiome. Cell 185, 3617–3636.e3619. 10.1016/j.cell.2022.08.003.

47. Liu, Y., Xu, J., Ren, X., Zhang, Y., Ke, Z., Zhou, J., and Wang, Y. (2022). Cholecystectomy-induced secondary bile acids accumulation ameliorates colitis through inhibiting monocyte/macrophage recruitment. Gut Microbes 14, 2107387. 10.1080/19490976.2022.2107387.

48. Zhao, S., Gong, Z., Zhou, J., Tian, C., Gao, Y., Xu, C., Chen, Y., Cai, W., and Wu, J. (2016). Deoxycholic Acid Triggers NLRP3 Inflammasome Activation and Aggravates DSS-Induced Colitis in Mice. Front Immunol 7, 536. 10.3389/fimmu.2016.00536.

49. Ward, J.B.J., Lajczak, N.K., Kelly, O.B., O’Dwyer, A.M., Giddam, A.K., Ní Gabhann, J., Franco, P., Tambuwala, M.M., Jefferies, C.A., Keely, S., et al. (2017). Ursodeoxycholic acid and lithocholic acid exert anti-inflammatory actions in the colon. Am J Physiol Gastrointest Liver Physiol 312, G550–G558. 10.1152/ajpgi.00256.2016.

50. Guarino-Vignon, P., Louis, E., Pham, H.P., Orianne, G., Tkacz, E., Brot, L., Mazzetti, E., Sedda, D., Ruffié, P., Rolhion, N., et al. (2026). Faecalibacterium prausnitzii EXL01 for the Maintenance of Steroid-induced Clinical Response or Remission in Patients with Crohn’s Disease: a first in human trial. Nat Commun 17. 10.1038/s41467-026-72375-y.

51. Pinheiro, I., Bolca, S., Van den Bossche, L., Vanhove, W., Van Ryckeghem, S., Gottardi, D., Laukens, D., and Possemiers, S. (2025). MH002, a Novel Butyrate-Producing Consortium of Six Commensal Bacterial Strains Has Immune-Modulatory and Mucosal-Healing Properties. Int J Mol Sci 26. 10.3390/ijms26136167.

52. Maldonado-Gomez, M.X., Martinez, I., Bottacini, F., O’Callaghan, A., Ventura, M., van Sinderen, D., Hillmann, B., Vangay, P., Knights, D., Hutkins, R.W., and Walter, J. (2016). Stable Engraftment of Bifidobacterium longum AH1206 in the Human Gut Depends on Individualized Features of the Resident Microbiome. Cell Host Microbe 20, 515–526. 10.1016/j.chom.2016.09.001.

53. Wang, Y., Choo, J.M., Richard, A.C., Papanicolas, L.E., Wesselingh, S.L., Taylor, S.L., and Rogers, G.B. (2024). Intestinal persistence of Bifidobacterium infantis is determined by interaction of host genetics and antibiotic exposure. ISME J 18. 10.1093/ismejo/wrae107.

54. Kim, S.W., Suda, W., Kim, S., Oshima, K., Fukuda, S., Ohno, H., Morita, H., and Hattori, M. (2013). Robustness of gut microbiota of healthy adults in response to probiotic intervention revealed by high-throughput pyrosequencing. DNA Res 20, 241–253. 10.1093/dnares/dst006.

55. Yang, J., Tsukimi, T., Yoshikawa, M., Suzuki, K., Takeda, T., Tomita, M., and Fukuda, S. (2019). Cutibacterium acnes (Propionibacterium acnes) 16S rRNA Genotyping of Microbial Samples from Possessions Contributes to Owner Identification. mSystems 4. 10.1128/mSystems.00594-19.

56. Caporaso, J.G., Kuczynski, J., Stombaugh, J., Bittinger, K., Bushman, F.D., Costello, E.K., Fierer, N., Pena, A.G., Goodrich, J.K., Gordon, J.I., et al. (2010). QIIME allows analysis of high-throughput community sequencing data. Nat Methods 7, 335–336. 10.1038/nmeth.f.303.

57. Earle, K.A., Billings, G., Sigal, M., Lichtman, J.S., Hansson, G.C., Elias, J.E., Amieva, M.R., Huang, K.C., and Sonnenburg, J.L. (2015). Quantitative Imaging of Gut Microbiota Spatial Organization. Cell Host Microbe 18, 478–488. 10.1016/j.chom.2015.09.002.

58. Ishii, C., Suzuki, M., Murakami, S., Song, I., Soejima, Y., Kato, M., and Fukuda, S. (2025). Ecologically robust gut environment associated with personalized metabolic responses in a Japanese cohort. Gut Microbes Rep 2, 2574930. 10.1080/29933935.2025.2574930.

59. Yang, J., Song, I., Saito, M., Hartanto, T., Ichinohe, T., and Fukuda, S. (2025). Partially hydrolyzed guar gum attenuates symptoms and modulates the gut microbiota in a model of SARS-CoV-2 infection. Gut Microbiome (Camb) 6, e1. 10.1017/gmb.2024.7.

60. Li, W., and Godzik, A. (2006). Cd-hit: a fast program for clustering and comparing large sets of protein or nucleotide sequences. Bioinformatics 22, 1658–1659. 10.1093/bioinformatics/btl158.

61. Katoh, K., and Standley, D.M. (2013). MAFFT multiple sequence alignment software version 7: improvements in performance and usability. Mol Biol Evol 30, 772–780. 10.1093/molbev/mst010.

62. Shen, W., Sipos, B., and Zhao, L. (2024). SeqKit2: A Swiss army knife for sequence and alignment processing. Imeta 3, e191. 10.1002/imt2.191.

63. Bushnell, B. (2014). BBMap: A Fast, Accurate, Splice-Aware Aligner. Lawrence Berkeley National Laboratory. https://escholarship.org/uc/item/1h3515gn.

64. Bolger, A.M., Lohse, M., and Usadel, B. (2014). Trimmomatic: a flexible trimmer for Illumina sequence data. Bioinformatics 30, 2114–2120. 10.1093/bioinformatics/btu170.

65. Constantinides, B., Hunt, M., and Crook, D.W. (2023). Hostile: accurate decontamination of microbial host sequences. Bioinformatics 39. 10.1093/bioinformatics/btad728.

66. Boyd, J.A., Woodcroft, B.J., and Tyson, G.W. (2018). GraftM: a tool for scalable, phylogenetically informed classification of genes within metagenomes. Nucleic Acids Res 46, e59. 10.1093/nar/gky174.

