## supplementary information for "Mucosa-associated *Adlercreutzia equolifaciens* attenuates colitis through hyperactive bile acid hydrolase"

#### DSS-induced colitis in conventional mice

Male C57BL/6J mice were purchased from CLEA Japan at 8 weeks of age and housed under conventional conditions. Mice were fed a standard chow diet (CE-2; CLEA Japan) and acclimated for 2 weeks before the experiment. Mice were then administered 2% (w/v) dextran sulfate sodium (DSS; MP Biomedicals) in their drinking water for 6 consecutive days, followed by regular drinking water. Fecal samples were collected daily throughout the experimental period.

#### RNA sequencing and data analysis

Total RNA was extracted from distal colon tissues. Briefly, tissues were homogenized in TRIzol (Thermo Fisher Scientific) using four 3-mm zirconia beads. After addition of chloroform and phase separation, the aqueous phase was collected and mixed with an equal volume of 70% ethanol. The mixture was applied to a gDNA Eliminator column, and total RNA was subsequently purified using the RNeasy Plus Mini Kit (QIAGEN) according to the manufacturer’s instructions. Purified total RNA was submitted to Rhelixa, Inc. for library preparation, RNA sequencing, and bioinformatic analysis. Poly(A)+ mRNA was isolated using the NEBNext Poly(A) mRNA Magnetic Isolation Module (New England Biolabs), and strand-specific RNA-seq libraries were prepared using the NEBNext Ultra II Directional RNA Library Prep Kit (New England Biolabs). Libraries were sequenced on an Illumina NovaSeq 6000 platform with 150-bp paired-end reads. Raw sequencing reads were assessed using FastQC (v0.11.7, https://www.bioinformatics.babraham.ac.uk/projects/fastqc/), and adapter sequences and low-quality bases were removed using Trimmomatic (v0.38) [1]. Trimmed reads were aligned to the Mus musculus GRCm38 reference genome using HISAT2 (v2.1.0) [2]. Uniquely mapped reads were quantified using featureCounts (v1.6.3) [3] with Ensembl release 102 gene annotations. Gene expression levels were calculated as transcripts per million (TPM). Differential expression analysis was performed using DESeq2 (v1.24.0) [4] with relative log expression (RLE) normalization. Genes with |log2 fold change| > 1 and Benjamini-Hochberg-adjusted $P < 0.05$ were considered differentially expressed.

#### Gene ontology enrichment analysis

Gene Ontology (GO) enrichment analysis was performed using ShinyGO (v0.86) [5]. Genes that were significantly upregulated in both *A. equolifaciens* colonization and taurine supplementation experiments were subjected to GO Biological Process enrichment analysis. The intersection of genes included in the differential expression analyses of the two experiments was used as the background gene set. GO terms with a false discovery rate (FDR) < 0.05 were considered significantly enriched.

#### BSH genome insertion

Control gene mVenus and AeBSH were inserted into gatC gene locus of E. coli BW25113 strain. The mVenus insertion fragment was constructed as below. The Ptrc promoter sequence was generated from gene synthesis (Eurofins Genomics). Fluorescence protein mVenus was amplified by primers Ptrc_mVenus_Fw / TlipO-FRT-ntpII Rv from pCPE72401 and used as control gene [6]. The Kanamycin resistance gene nptII was amplified by primers FRT-ntpII-TlipO Fw / nptII-T7term Rv for mVenus. The T7 terminator was amplified from pET21b by primers T7term Fw / T7-term_intS_Rv and used for the prevention of polar effect to the downstream genes. The 4 fragments were assembled by HiFi assembly. After that, the products was amplified by primers intS_Ptrc_Fw / T7-term_intS_Rv with 20 bases complement sequences of the upstream and downstream sequence of intS. AeBSH was amplified by primers Ptrc_AeBSH_Fw / insert_AeBSH_Rv from genome of *A. equolifaciens* JCM14811. The Kanamycin resisitance gene nptII was amplified from The mVenus insertion fragment by nptII_Fw / nptII-T7term Rv for AeBSH. The fragments were assembled and amplified with the same method to mVenus insertion fragment. Insertion was performed by lambda red method using pREDCas9 as previous study [7]. pREDCas9 was a gift from Tao Chen (Addgene plasmid # 71541 ; http://n2t.net/addgene:71541 ; RRID:Addgene_71541) [8]. After the genomic insertion by lambda red method, the insertion fragments were verified by Sanger sequencing.

#### References


1. Bolger, A.M., Lohse, M., and Usadel, B. (2014). Trimmomatic: a flexible trimmer for Illumina sequence data. Bioinformatics *30*, 2114-2120. 10.1093/bioinformatics/btu170.
2. Kim, D., Paggi, J.M., Park, C., Bennett, C., and Salzberg, S.L. (2019). Graph-based genome alignment and genotyping with HISAT2 and HISAT-genotype. Nat Biotechnol *37*, 907-915. 10.1038/s41587-019-0201-4.
3. Liao, Y., Smyth, G.K., and Shi, W. (2014). featureCounts: an efficient general purpose program for assigning sequence reads to genomic features. Bioinformatics *30*, 923-930. 10.1093/bioinformatics/btt656.
4. Love, M.I., Huber, W., and Anders, S. (2014). Moderated estimation of fold change and dispersion for RNA-seq data with DESeq2. Genome Biol *15*, 550. 10.1186/s13059-014-0550-8.
5. Ge, S.X., Jung, D., and Yao, R. (2020). ShinyGO: a graphical gene-set enrichment tool for animals and plants. Bioinformatics *36*, 2628-2629. 10.1093/bioinformatics/btz931.
6. Ando, T., Nomura, N., and Obana, N. (2026). Identification of genes involved in extracellular DNA release during biofilm formation in Clostridium perfringens. Anaerobe *98*, 103052. 10.1016/j.anaerobe.2026.103052.
7. Tsukimi, T., Obana, N., Shigemori, S., Arakawa, K., Miyauchi, E., Yang, J., Song, I., Ashino, Y., Wakayama, M., Soga, T., et al. (2024). Genetic mutation in *Escherichia coli* genome during

adaptation to the murine intestine is optimized for the host diet. mSystems *9*, e0112323. 10.1128/msystems.01123-23.

8. Li, Y., Lin, Z., Huang, C., Zhang, Y., Wang, Z., Tang, Y.J., Chen, T., and Zhao, X. (2015). Metabolic engineering of Escherichia coli using CRISPR-Cas9 meditated genome editing. Metab Eng *31*, 13-21. 10.1016/j.ymben.2015.06.006.


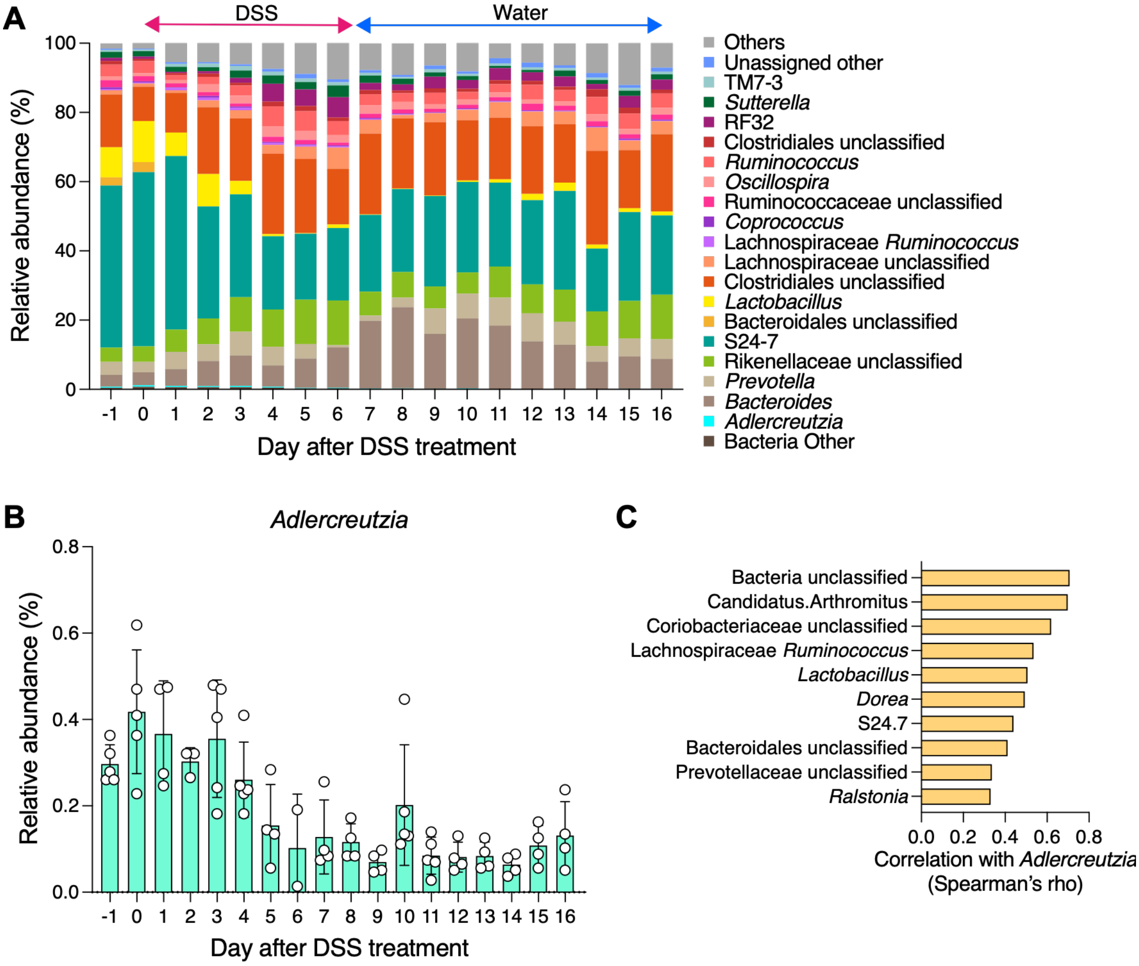


Supplementary Figure 1. The relative abundance of the genus *Adlercreutzia* decreased following DSS treatment.

(A) Gut microbiota composition following dextran sulfate sodium (DSS) treatment. Conventionally raised mice (n = 5) received 2% DSS in drinking water from day 0 to day 6, followed by regular drinking water from day 7 onward.

(B) Relative abundance of the genus *Adlercreutzia* after DSS treatment. Data represent mean ± SD.

(C) Bacterial genera positively correlated with the relative abundance of *Adlercreutzia*. Only genera with FDR-adjusted $P$ values < 0.05 are shown.

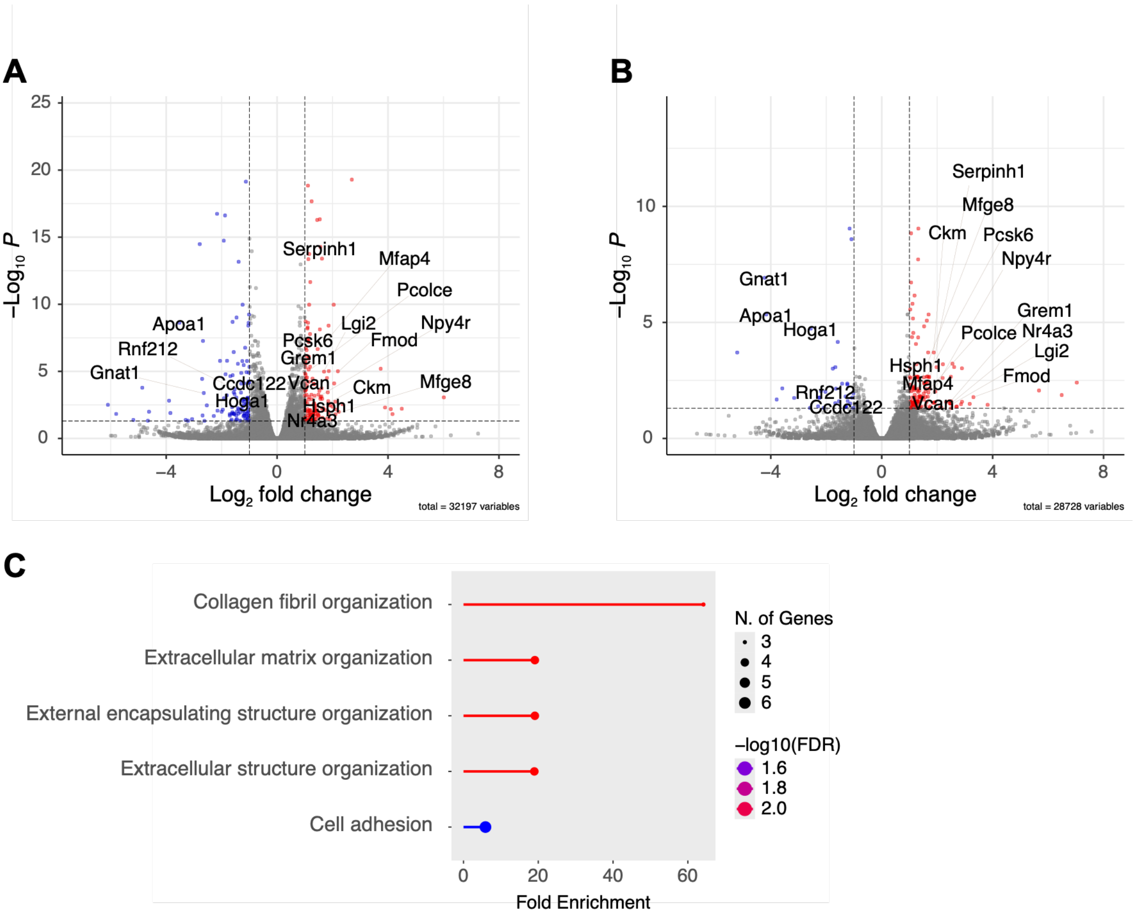


Supplementary Figure 2. Transcriptomic changes induced by *A. equolifaciens* colonization and taurine treatment.

(A) Volcano plot comparing gnotobiotic mice colonized with *A. equolifaciens* and *M. gnavus* with those colonized with *M. gnavus* alone.

(B) Volcano plot comparing taurine-treated and untreated germ-free mice. Water was administered to the untreated control group.

Red points indicate significantly upregulated genes ($\log_2$ fold change $> 1$ and $P < 0.05$), blue points indicate significantly downregulated genes ($\log_2$ fold change $< -1$ and $P < 0.05$), and gray points indicate genes that did not meet these significance criteria. Volcano plots were generated using the EnhancedVolcano package in R.

(C) Gene Ontology (GO) enrichment analysis of genes commonly upregulated in *A. equolifaciens*-colonized and taurine-supplemented mice. The 13 genes that were significantly upregulated in both comparisons were subjected to GO Biological Process enrichment analysis using ShinyGO. The x-axis indicates fold enrichment, dot size represents the number of genes associated with each GO term, and color indicates −log10(FDR). Only significantly enriched terms (FDR < 0.05) are shown.

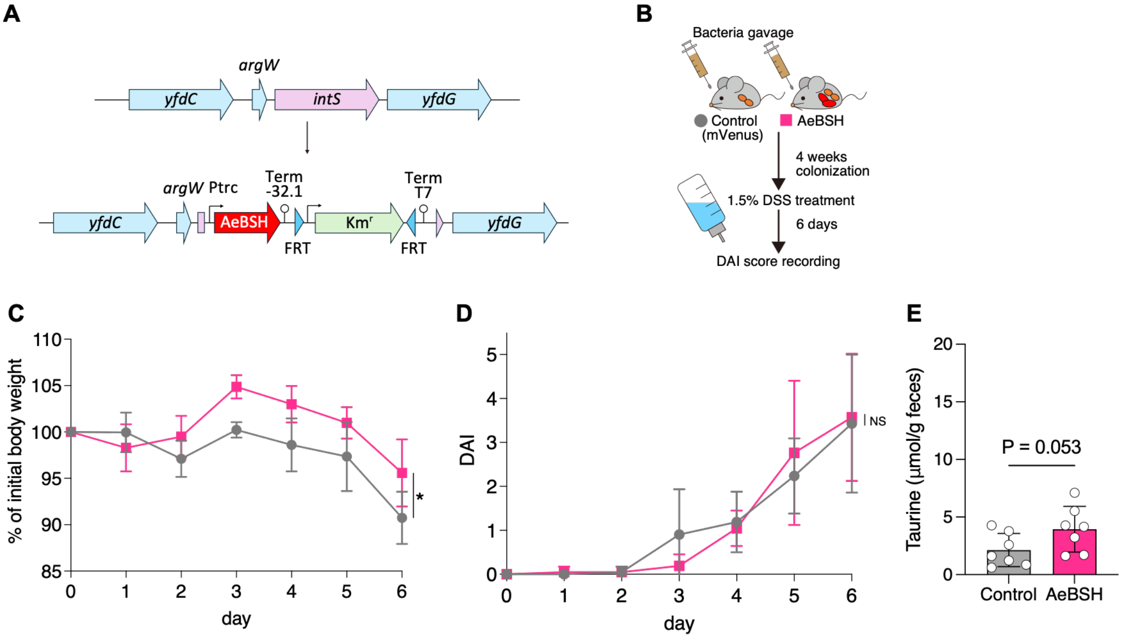


Supplementary Figure 3. AeBSH overexpressed *E. coli* attenuated DSS-induced colitis.

(A) Schematic representation of the construction of an AeBSH-expressing E. coli strain by genomic insertion of the AeBSH-encoding gene into *E. coli* BW25113 Δ*gatC*.

(B) Schematic overview of the experimental design. Mice (n = 7 per group) were colonized with the respective *E. coli* strains for 4 weeks, followed by administration of 1.5% DSS in drinking water ad libitum to induce colitis.

(C and D) Changes in body weight (C) and DAI scores (D) during DSS administration. Only mice that survived throughout the experiment were included in the body weight analysis (C). Gray indicates control mice colonized with *E. coli* BW25113 Δ*gatC*, and pink indicates mice colonized with the AeBSH-expressing strain. Data are presented as mean ± SD.

(E) Taurine concentrations in fecal samples collected on day 0.

Statistical analysis: two-way ANOVA (C and D) and Mann–Whitney U test (E). *$P < 0.05$.

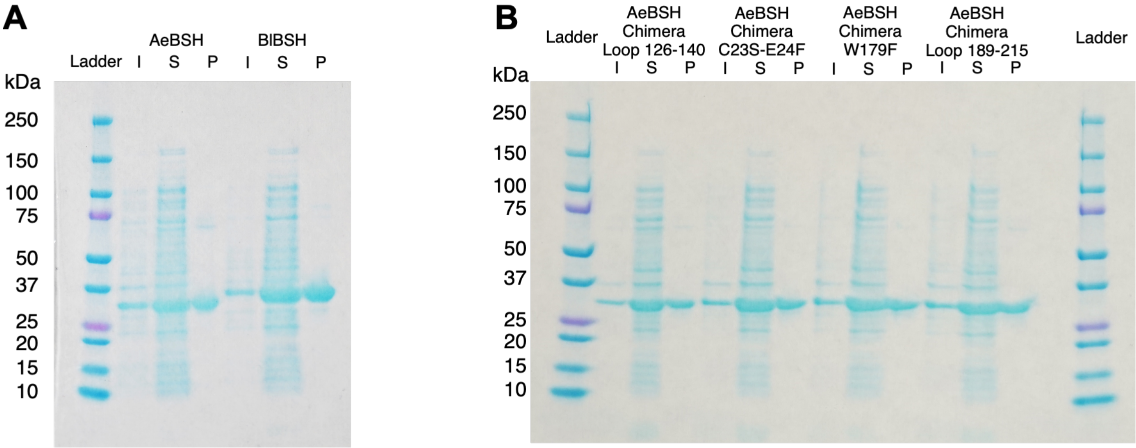


Supplementary Figure 4. SDS–PAGE analysis of BSH proteins.

(A) SDS–PAGE analysis of AeBSH and BlBSH.

(B) SDS–PAGE analysis of AeBSH chimeric proteins.

I: insoluble fraction; S: soluble fraction; P: purified protein after His-tag affinity purification, concentration, and desalting. The insoluble fractions were resuspended in a volume of buffer equivalent to that of the corresponding soluble fractions. Purified protein samples were diluted 100-fold before SDS–PAGE analysis.

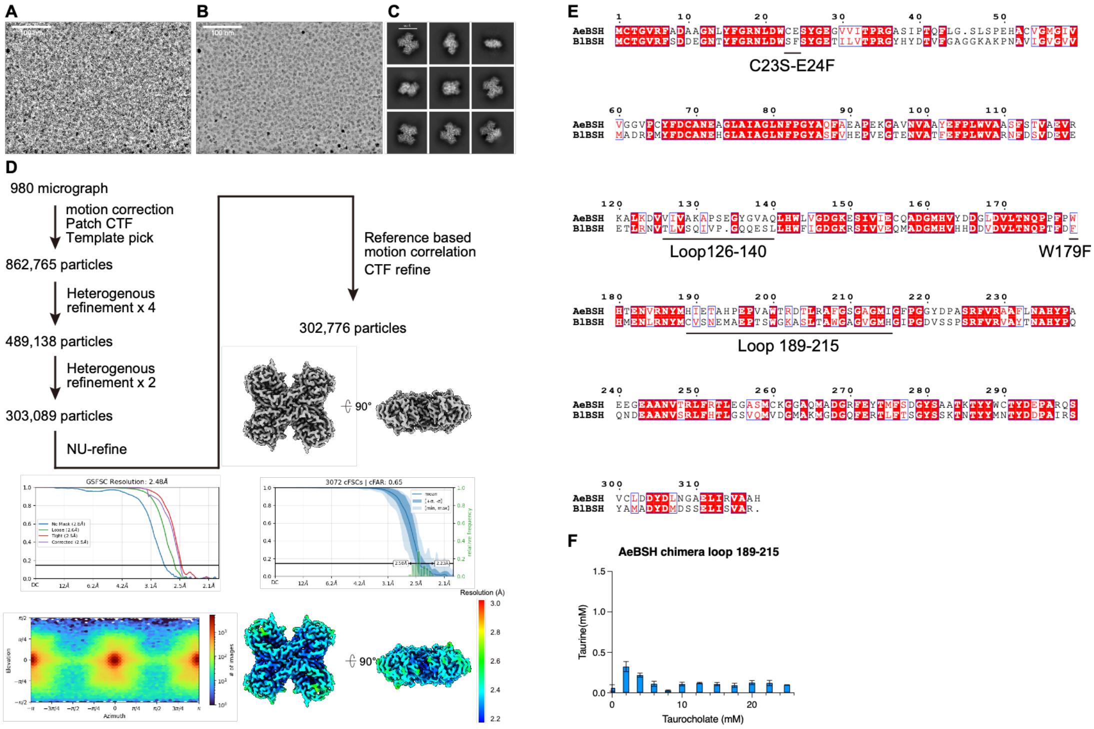



Supplementary Figure 5. Structural analysis of AeBSH.

(A) A representative cryo-EM image of the AeBSH.

(B) A denoised cryo-EM image of the AeBSH.

(C) Representative 2D average classes. Scale bar, 90 Å.

(D) Single-particle cryo-EM image processing workflow. Fourier shell correlation curves and angular distribution for the 3D reconstructions were generated by non-uniform refinement.

(E) Amino acid sequence alignment of AeBSH and BlBSH.

(F) TCA deconjugation activity of AeBSH loop 189–215 was measured at TCA concentrations ranging from 0 to 25 mM (0, 2, 4, 6, 8, 10, 12.5, 15, 17.5, 20, 22.5, and 25 mM). Taurine concentrations were measured after incubation for 1 min at 37°C using the ninhydrin assay. Data are presented as mean ± SD (n = 3).

### Supplementary Table 1. Cryo-EM data collection, processing and refinement statics

| | AeBSH tetramer |
|---|---|
| **Data collection and processing** | |
| Magnification | 105,000 |
| Voltage (kV) | 300 |
| Electron exposure ($e^{-}/Å^{2}$) | 63.8 |
| Defocus range (μm) | -0.8 to -1.6 |
| Pixel size (Å) | 0.83 |
| Symmetry imposed | D2 |
| Initial particle images (no.) | 862,765 |
| Final particle images (no.) | 302,776 |
| Map resolution (Å) | 2.48 |
| FSC threshold | 0.143 |
| **Refinement** | |
| Model composition | |
| Non-hydrogen atoms | 9,644 |
| Protein residues | 1,268 |
| Nucleotide residues | 0 |
| Ligands | 0 |
| R.m.s. deviations | |
| Bond lengths (Å) | 0.003 |
| Bond angles (°) | 0.522 |
| Validation | |
| MolProbity score | 0.64 |
| Clashscore | 0.37 |
| Ramachandran plot | |
| Favored (%) | 98.41 |
| Allowed (%) | 1.59 |
| Outlier (%) | 0 |

**Supplementary Table 2. Primers used in this study**

| Name | Sequence (5’- 3’) |
| --- | --- |
| 27Fmod | AGRGTTTGATYMTGGCTCAG |
| 338R | TGCTGCCTCCCGTAGGAGT |
| intS_Ptrc_Fw | ACGGGTAAAAAGTGGATAAAATAATTTTACCCACCGGATTTTTACCCATGGGCAAATATTCTGAAATGAGC |
| T7-term_intS_Rv | TTGTGCTATTCGATAGTTGTTAAGGTCGCTCACTCCACCTTCTCATCAAGATCCGGATATAGTTCCTCC |
| Ptrc_AeBSH_Fw | CAATTTCACACAGGAAACAGACCATGTGCACGGGCGTTCGTTTTGC |
| insert_AeBSH_Rv | TAACCTTTATCGTCATCATCTTTATAATCGTCGACTTAGGCCGCCACGCGGATGAGTTCG |
| nptII Fw | TAAGTCGACGATTATAAAGATGATG |
| nptII-T7term Rv | GTTAGCAGCCGGATCTCATGTAGGCTGGAGCTGCTTCG |
| T7term Fw | CGAAGCAGCTCCAGCCTACATGAGATCCGGCTGCTAAC |
| Ptrc_mVenus_Fw | CAATTTCACACAGGAAACAGACCATGTCTAGATCAAAAGGAGAAGAAC |
| TlipO-FRT-ntpII Rv | gtcgacggatccccggaatTAAGCTATAGTATAAACAAGTAGCA |
| FRT-ntpII-TlipO Fw | CTTGTTTATACTATAGCTTAattccggggatccgtcgacc |
| Histag_pET21b_Fw | CACCACCACCACCACCACTGATGAGATCCGGCTGCTAAC |
| ATG_pET21b_Rv | CATATGTATATCTCCTTCTTAAAGTTA |
| AeBSH_Fw | AGAAGGAGATATACATATGTGCACGGGCGTTCGTTTTGCCG |
| AeBSH_Rv | TCAGTGGTGGTGGTGGTGGTGGGCCGCCACGCGGATGAGTTCG |
| BlBSH_Fw | AGAAGGAGATATACATATGTGCACCGGCGTGCGCTTCAGCG |
| BlBSH_Rv | TCAGTGGTGGTGGTGGTGGTGGCGCGCCACGCTAATCAGTTCGC |
| AeBSH_A_Fw | ACCCTGGTGAGCCAGATCGTGCCGGGCCAGCAGGAATCACTGCTGCACTGGCTGGTAGGCG |
| AeBSH_A_Rv | CAGTGATTCCTGCTGGCCCGGCACGATCTGGCTCACCAGGGTAACGTCCTTAAGCGCCTTGC |
| AeBSH_B_Fw | CTCGATTGGTCTTTTAGCTACGGCGAGGGCGTGGTCATCAC |
| AeBSH_B_Rv | CGTAGCTAAAAGACCAATCGAGGTTGCGGCCGAAATACAAGTTGC |
| AeBSH_C_Fw | CCCTTCCATACCGAGAATGTGCGTAACTATATGCAC |
| AeBSH_C_Rv | TTACGCACATTCTCGGTATGGAAGGGGAAGGGCGGCTGGTTG |

| | |
|---|---|
| AeBSH_D_Fw | TGCGTGAGCAACGAAATGGCGGAACCGACCTCTTGGGGCAAAGCG<br>AGCCTGACCGCGTGGGGCGCCGGCGTGGGCATGCACGGGTTCCCG<br>GGCGGCTAC |
| AeBSH_D_Rv | GGTCGGTTCCGCCATTTCGTTGCTCACGCACATATAGTTACGCACA<br>TTCTCGGTATGCC |
